# Baculovirus engages the nuclear pore via polar recruitment of transport receptors

**DOI:** 10.64898/2026.12.16.774398

**Authors:** Constantine Petridis, Amy Wei-Lun Tsai, Rita Anoh, Nicholas A. Swanson, Matthew J. Dunn, Taro Ohkawa, Fabian Schulte, Matthew D. Welch, Thomas U. Schwartz

**Affiliations:** Department of Biology, Massachusetts Institute of Technology, Cambridge, MA, USA; Department of Molecular and Cell Biology, University of California, Berkeley, Berkeley, CA, USA; Whitehead Institute for Biomedical Research, Cambridge, MA, USA

## Abstract

Viruses infecting non-dividing cells must cross the nuclear envelope through nuclear pore complexes (NPCs), whose ∼60-nm central channel is gated by a phenylalanine-glycine (FG) permeability barrier. Nuclear transport receptors (NTRs) shuttle large cargo across this barrier, but capsids near the NPC size limit, such as HIV-1 and baculoviruses, are too large for classical NTR-mediated transport. HIV-1 (∼60 × 120 nm) circumvents this by using its capsid as an NTR mimic to pass the permeability barrier autonomously. Baculoviruses, including Autographa californica multiple nucleopolyhedrovirus (AcMNPV), have rod-shaped capsids (∼50 × 250–300 nm) that traverse NPCs, but their import mechanism is unresolved. We show that the AcMNPV capsid uses its rod-like structure and compositional asymmetry to recruit NTRs primarily, if not exclusively, at its poles. This polarized recruitment enables NTR-mediated engagement of the FG phase without expanding the capsid’s effective cross-sectional diameter beyond what the pore can accommodate. Our findings reveal a distinct mechanism for viral nuclear import at the NPC size threshold.

## Introduction

Many viruses infecting eukaryotes rely on delivery of their genomes into host cell nuclei for replication. Successful infection, therefore, requires overcoming the barrier presented by the nuclear envelope (NE). Accordingly, viruses with a nuclear stage typically access the nucleus either during mitosis, when the NE breaks down, or by passing through the nuclear pore complex (NPC) in non-dividing cells.

NPCs are ∼110 MDa supramolecular complexes that form exclusive openings in the NE for controlled macromolecular exchange^1^. Each NPC is built from multiple copies of ∼30 unique proteins termed nucleoporins (Nups) that follow an eightfold rotational symmetry around a ∼60-nm-wide central transport channel^2–4^. Selective permeability of the NPC is governed by approximately 10 Nups with intrinsically disordered regions rich in phenylalanine-glycine (FG) dipeptide repeats (termed “FG-Nups”). These FG-Nups form a dense, hydrogel-like sieve through multivalent cohesive interactions among their FG repeats^5–7^. This sieve enables passive diffusion of molecules smaller than approximately 40 kDa (∼5 nm). In contrast, passage of larger macromolecules requires a nuclear localization signal (NLS) to recruit nuclear transport receptors (NTRs)^8–10^.

Classical NLS motifs are typically degenerate stretches of positively charged amino acids, organized into one (monopartite) or two (bipartite) clusters, and located in flexible or disordered regions of protein cargo^9,10^. These NLS motifs are directly recognized by the NTR importin-α (∼60 kDa), which functions as an adapter, linking NLS-bearing cargo to importin-β1 (∼100 kDa). Because importin-β1 interacts favorably with the FG-phase, the resulting heterotrimeric complex can navigate the NPC permeability barrier^9,10^. Driving this directional transport cycle is the Ran gradient^11^. Following initial translocation of cargo, high nuclear concentrations of RanGTP bind to importin-β1, triggering cargo release from importin-α. NTRs are then recycled to the cytoplasm, where RanGTP hydrolysis to RanGDP promotes its dissociation from importin-β1, ultimately resetting the components of the importin-α/β1 transport complex to their “cargo-ready” state.

Viruses that infect non-dividing cells maintain capsids too large to passively diffuse across the NPC and must therefore adopt various strategies to passage the pore depending on their capsid size^12–16^. Capsids can be placed into three main regimes based on constraints imposed by the NPC. In regime 1 are capsids considerably smaller than the 60 nm diameter of the pore; these capsids often decorate their surface with host NTRs to achieve nuclear entry (e.g. hepatitis B virus)^12–15^. Regime 2 capsids are larger than 60 nm; these capsids must undergo disassembly prior to nuclear entry or inject their genome following docking at the NPC (e.g. adenovirus and herpesvirus, respectively)^12–16^. In regime 3, capsids are near the 60 nm size threshold of the NPC central channel; these capsids are small enough to traverse the NPC intact, yet too large to transit the pore following bulk NTR coating, which would expand the effective capsid diameter (∼10–15 nm increase) beyond 60 nm. Within this third regime, HIV-1 conical capsids (∼60 nm × 120 nm) circumvent this size constraint by directly engaging with FG-Nups – functioning as their own NTR – to pass the NPC^17,18^. However, it is unknown whether this import mechanism is generalized to other regime 3 viruses or if alternative strategies are employed to address the same size limitations.

To gain mechanistic insight into the nuclear transit of other intact viral capsids through the NPC, we examined translocation of the archetypal baculovirus species, Autographa californica multiple nucleopolyhedrovirus (AcMNPV; ∼50 nm × 250–300 nm), which belongs to regime 3 as defined above. Baculoviruses are enveloped, dsDNA insect viruses with genome sizes ranging from 80 to 180 kbp^19^. These viruses are used to produce recombinant proteins in laboratories worldwide^20^, are deployed as biopesticides in agriculture^21^, and are being developed as gene delivery vehicles for mammalian cells^22–24^. During their infection cycle, virions exist in two forms – occlusion-derived viruses (ODVs) and budded viruses (BVs) – both of which protect a circular genome within a rod-like capsid structure with distinct apical and basal poles^19^. Baculovirus capsids navigate to the NE and enter the nucleus via an actin-based propulsion mechanism^25–27^. In non-dividing cells, intact capsids are observed passaging the NPC central channel in a polar, head-to-tail orientation, implying initial engagement of the capsid apical surface with the NPC FG-barrier^28^. Nevertheless, the molecular interactions that occur between the baculovirus capsid and NPC during this process remain unclear.

While NTR-mediated transport represents the canonical pathway through the NPC, nuclear entry of baculovirus capsids has been shown to proceed independently of the Ran-GTPase cycle, raising the possibility that ingress could occur independently of NTRs^27^. However, unlike canonical transport, which relies on the Ran cycle to sustain repeated rounds of import by driving cargo release and NTR recycling, these steps would be dispensable for a singular, non-iterative, infection event. Critically, bypass of the Ran cycle does not, by itself, exclude an initial, Ran-independent interaction between host NTRs and the capsid at the FG-barrier.

Several lines of evidence are consistent with an NTR–capsid interaction, though none directly establishes it. For example, a number of fluorescently tagged baculovirus capsid proteins accumulate in the nucleus following transient expression or viral infection^29–31^, implying nuclear entry can occur for individual capsid components, but direct NTR-mediated transport has not been demonstrated for any of them. Furthermore, computational tools such as cNLS Mapper^32^ have flagged putative classical NLS motifs within a subset of baculovirus capsid proteins^31^; however, these sequence-based predictions cannot resolve whether such motifs are surface-accessible to NTRs in the context of the intact, assembled capsid, or if this accessibility would permit interaction with the NPC FG-barrier. Separately, knockdown or overexpression of individual importin-α paralogs alter infectivity of a related baculovirus species^33^. Still, these approaches are susceptible to pleiotropic effects on nuclear transport, necessitating a more targeted strategy to validate these findings. Here, using biochemical, structural, and functional approaches, we establish the molecular basis by which the baculovirus capsid initially engages the NPC FG-phase to enable its translocation.

## Results

### AcMNPV capsids associate with a broad range of NTRs

To probe for protein interactors that could mediate baculovirus passage across the NPC, we performed a co-pelleting assay using purified AcMNPV capsids and cytoplasmic lysate derived from *Spodoptera frugiperda* (Sf21) cells. To obtain clean and intact capsids, we removed viral envelopes from BVs using a melittin/digitonin treatment. Negative-stain transmission electron microscopy (TEM) confirmed that the resulting capsids maintained their characteristic features, including the apical head, helical cylinder, and base. Furthermore, the viral genome remained encapsulated, as indicated by the presence of an electron-dense capsid cylinder (Fig. 1A).

**Figure 1.**
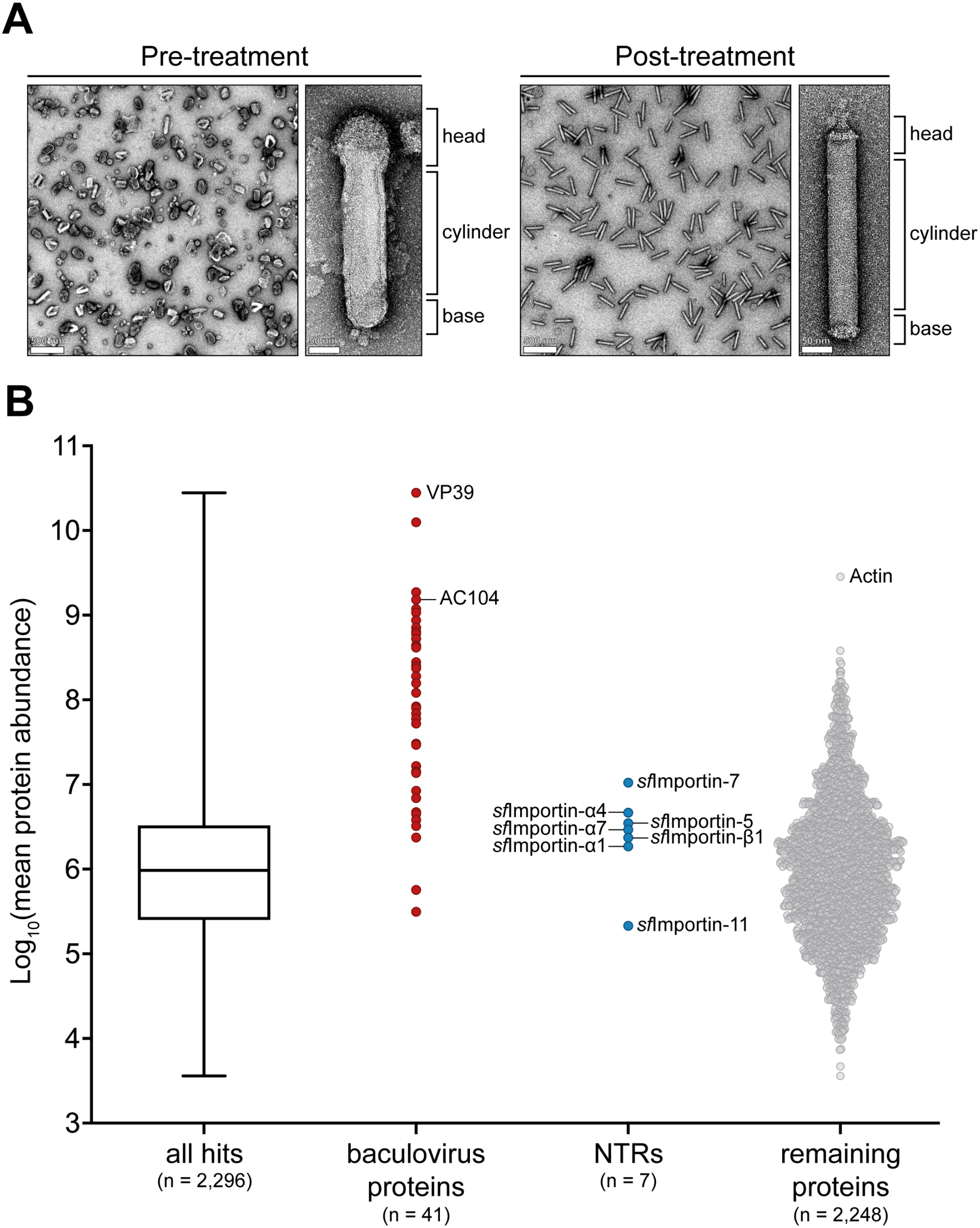
Identification of NTRs that interact with AcMNPV capsids. **(A)** Representative negative-stain electron micrographs depicting baculovirus capsids before and after removal of their viral envelopes following melittin/digitonin treatment. Treated capsids remain intact and maintain their apical head, cylinder, and base. Scale bars: 500 nm (cohort of capsids), 50 nm (individual capsid). **(B)** 2,296 unique protein hits were generated following LC-MS/MS analysis of capsids co-pelleted with insect cell lysate (n = 3). Mean protein abundance was plotted for all identified proteins along with the interquartile range. Abundant proteins include capsid proteins (red) and actin (grey). Several abundant NTRs were identified within co-pelleted samples (blue).

Following purification, de-enveloped capsids were incubated with Sf21 cytoplasmic lysate. Exploiting their large size, we sedimented capsids by centrifugation (20,000 ×g, 45 min) (Fig. S1) and analyzed the resulting pellet for co-pelleting cytoplasmic proteins via liquid chromatography-tandem mass spectrometry (LC-MS/MS). Importantly, the lysate was pre-cleared at the same speed and duration to remove proteins that could pellet independently of capsids. LC-MS/MS of co-pelleted samples (n = 3) yielded 2,296 unique proteins (Fig. 1B). As expected, capsid proteins including VP39, the baculovirus major capsid protein, together with host actin – a well-characterized capsid interactor^25–27,34–36^ – were among the most abundant proteins detected. Our analysis further revealed several abundant *S. frugiperda* NTRs, which were previously named based on their sequence relationship to human NTRs^37^ (Table S2); for clarity, we hereafter denote *S. frugiperda* NTRs with the prefix *“sf”* and human NTRs with the prefix *“hs”*. The identified NTRs include three paralogs of the classical NTR adapter importin-α (*sf*Importin-α1, -α4, and -α7), their obligate transport receptor *sf*Importin-β1, and three non-classical NTRs (*sf*Importin-5, −7, and -11). Notably, the recovered *sf*Importin-α paralogs span all three importin-α subfamilies defined in humans and differ in their NLS interactions: *sf*Importin-α1 recognizes only bipartite motifs, whereas *sf*Importin-α4 and *sf*Importin-α7 recognize both monopartite and bipartite NLS types^37^. Together, these results indicate that baculovirus capsids can associate with a diverse set of classical and non-classical NTRs.

### The AC104 capsid protein harbors putative surface-accessible NLS motifs

To better understand the observed association between intact baculovirus capsids and NTRs, we sought to identify and characterize capsid proteins harboring surface-accessible NLS motifs. Using AcMNPV BVs isolated from insect cell culture (Fig. 2A), we resolved the three main structural elements of the baculovirus capsid by cryo-EM: the apical head (3.8 – 6.8 Å resolution), cylinder (3.4 Å resolution), and base (3.9 – 4.3 Å resolution) (Fig. 2B, Fig. S3-5). Our reconstruction achieved resolutions comparable to those reported in previously published cryo-electron microscopy (cryo-EM) structures^38–41^, allowing us to assign 11 protein identities to our reconstructed capsid using existing atomic models (Fig. 2C, Fig. S3D, S4C, and S5D). Of these proteins, we detected density at the apical head corresponding to AC66 and Protein Tyrosine Phosphatase (PTP), as well as the DNA portal complex – structural elements first defined in BV capsids by *Effantin et al.*^38^ but absent or unassigned in earlier baculovirus structures^39–41^. At the base, we observed additional density at the exterior surface of the C7 plug that we could not assign, likely because of a symmetry mismatch or conformational heterogeneity (Fig. S6). *Johnstone et al.*^39^ previously proposed that this diffuse feature contains proteins involved in actin-based capsid motility, including the WASP-like viral protein, P78/83^42^. In support of this hypothesis, P78/83 was detected in our LC-MS/MS co-pelleting assay (Log_10_ intensity = 9.07; Fig. 1B), although we cannot directly assign the protein to this density.

**Figure 2.**
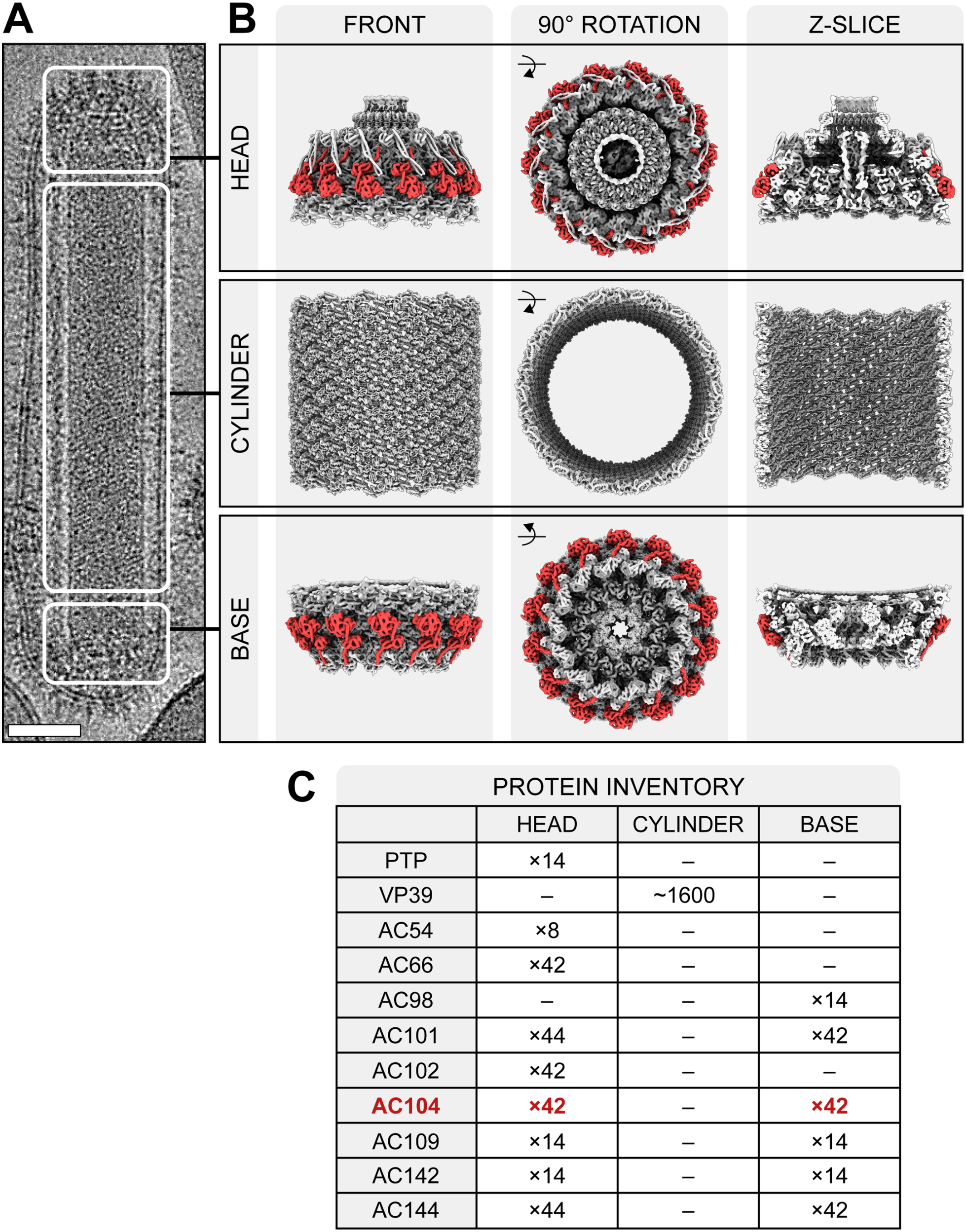
AC104 is a candidate NLS-bearing protein on the surface of the AcMNPV capsid. The three main structural components of the capsid (head, cylinder, base) are depicted here, both in a representative cryo-EM micrograph **(A)** and again as cryo-EM composite density maps **(B)**. **(C)** The protein inventory of the capsid, obtained by docking published atomic models^38^ into our density maps (Fig. S3-5), shows the location and copy number of each protein. Where used, “–” indicates that the protein is absent from the specified capsid structural element. Highlighted in red is the capsid protein, AC104, which appears at both the capsid head and base and contains putative, surface-exposed NLS motifs. Scale bar: 50 nm.

Our structure, in combination with previously published structures^38–41^, provides a comprehensive protein inventory of the resolved capsid components. Cross-referencing this inventory with all baculovirus capsid proteins reported to carry putative NLS motifs revealed four candidate proteins: VP39, AC101(C42), AC104(VP80), and AC144(EC27) (Table S3). However, given that the capsid traverses the NPC intact^28^, we only considered surface-exposed NLS motifs that would be accessible to cytoplasmic NTRs and enable capsid import into the nucleus. Inspection of the capsid structure revealed that VP39, AC101, and AC144 contain internally buried NLS motifs (Fig. S7). Thus, applying this criterion narrowed our candidates to a single protein: AC104 (Fig. 2, shown in red).

AC104 is present in 42 copies at both the capsid head and base, contributing a total of 84 subunits to the capsid. At each pole, three copies of AC104 constitute a protomer. Within the protomer, two copies of AC104 form a homodimer, while the third copy is positioned slightly closer to the axial terminus and forms contacts with additional capsid proteins that the homodimer does not (Fig. S3D and S5D). A total of 14 AC104 protomers collectively decorate the exterior surface of each pole with C14 symmetry about the longitudinal axis. Local refinement of AC104 at each pole allowed us to establish the overall placement and continuity of resolved N- and C-terminal residues for the AC104 protomer (Fig. S8). Nevertheless, across solved structures^38,39,41^, only the C-terminal portion (residues 462–690 in our model) of AC104 can be resolved (Fig. 3A). AlphaFold 3^43^ modeling predicts that the remainder of AC104 is largely flexible and disordered, congruent with a region harboring functional NLS motifs (Fig. 3B). Indeed, AC104 carries two putative motifs, ^424^KR[12aa]KRANR^442^ and ^469^KRRK^472^, consistent with classical bipartite and monopartite nuclear localization signals, respectively. Comparison of AcMNPV AC104 with homologs across a diverse range of *Alphabaculovirus* species reveals strong conservation of these NLS sequences (Fig. S9). Using the AlphaFold 3 prediction and our AC104 cryo-EM map, we positioned the NLS motifs relative to the capsid and established they are surface-exposed and likely accessible to NTRs (Fig. 3C). With each AC104 copy carrying two putative NLS motifs, our data suggest a remarkably high local density of 84 motifs at each capsid pole (Fig. 3D).

**Figure 3.**
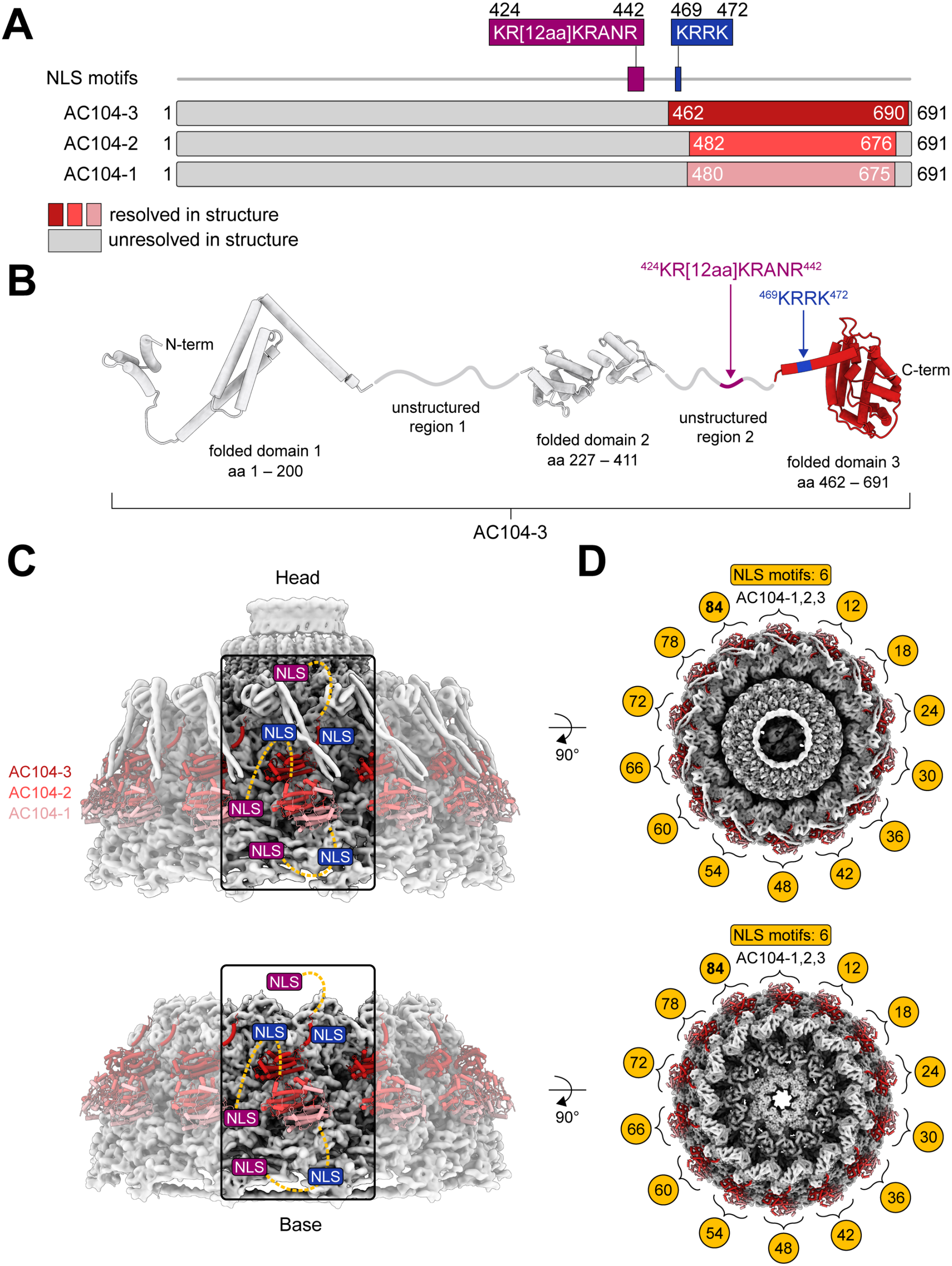
AC104 collectively displays up to 168 putative NLS motifs on the exterior of the AcMNPV capsid head and base. **(A)** Sequence map of the three AC104 copies (AC104-1/AC104-2/AC104-3) present within one protomer. Colored are residues resolved in our cryo-EM map (red), residues not modeled (grey), and predicted monopartite (blue) and bipartite (purple) NLS motifs. **(B)** AlphaFold 3 prediction of full-length AC104 (residues 1–691) with colors as in **A**. The model shows three folded domains connected by unstructured regions. **(C)** Modeling of AC104 protomers at both the capsid head and base. For a single AC104 protomer at each capsid pole, the unresolved N terminus of each AC104 copy is drawn as an extended path (dashed yellow line) and NLS motifs are placed according to their sequence positions. **(D)** Top-down views of the capsid head and base. Each protomer carries six putative NLS motifs. Assuming 14 identical AC104 protomers per pole, the entire capsid carries a predicted total of 168 surface-exposed NLS motifs.

### AC104 forms a complex with the NTRs importin-α7 and importin-β1

To determine whether AC104 is sufficient for NTR association with the capsid, we performed a series of size-exclusion chromatography (SEC) co-elution experiments designed to recapitulate key stages of the canonical NTR transport cycle (Fig. 4, Fig. S10). For each experiment, SEC peak fractions were analyzed by SDS-PAGE for complex composition. Given that *sf*Importin-α7 promiscuously binds both classical monopartite and bipartite NLS motifs^37^, we used it as our representative NTR adapter for all subsequent experiments. To this end, we first established whether *sf*Importin-α7 directly interacts with AC104 independently of *sf*Importin-β1. Co-incubation of purified *sf*Importin-α7 and AC104 in an equimolar ratio yielded a stable binary AC104·*sf*Importin-α7 complex, as resolved by SEC and SDS-PAGE (Fig. S10B). To reconstitute the initial NTR–cargo assembly event, which requires both an importin-α adapter and importin-β1, we next co-incubated equimolar ratio of purified AC104, *sf*Importin-α7, and *sf*Importin-β1. The three proteins formed a stable, heterotrimeric AC104·*sf*Importin-α7·*sf*Importin-β1 complex (Fig. 4A, Fig. S10D). During nuclear import, such a trimeric complex would be expected to traverse the NPC, where it would encounter a high local concentration of RanGTP in the nuclear interior. To model the RanGTP-rich nuclear milieu *in vitro*, we challenged the AC104·*sf*Importin-α7·*sf*Importin-β1 complex with a molar excess of RanQ69LΔC(GTP), a hydrolysis-deficient, GTP-locked Ran variant^44,45^. Consistent with the canonical nuclear transport cycle, RanQ69LΔC(GTP) disrupted the transport complex by engaging *sf*Importin-β1 and reducing the affinity of the *sf*Importin-α7·*sf*Importin-β1 interaction. This yielded two distinct complexes: AC104·*sf*Importin-α7 and *sf*Importin-β1·RanQ69LΔC(GTP) (Fig. 4B, Fig. S10E). Together, these data establish AC104 as *bona fide* cargo of the canonical *sf*Importin-α7·*sf*Importin-β1 transport complex.

**Figure 4.**
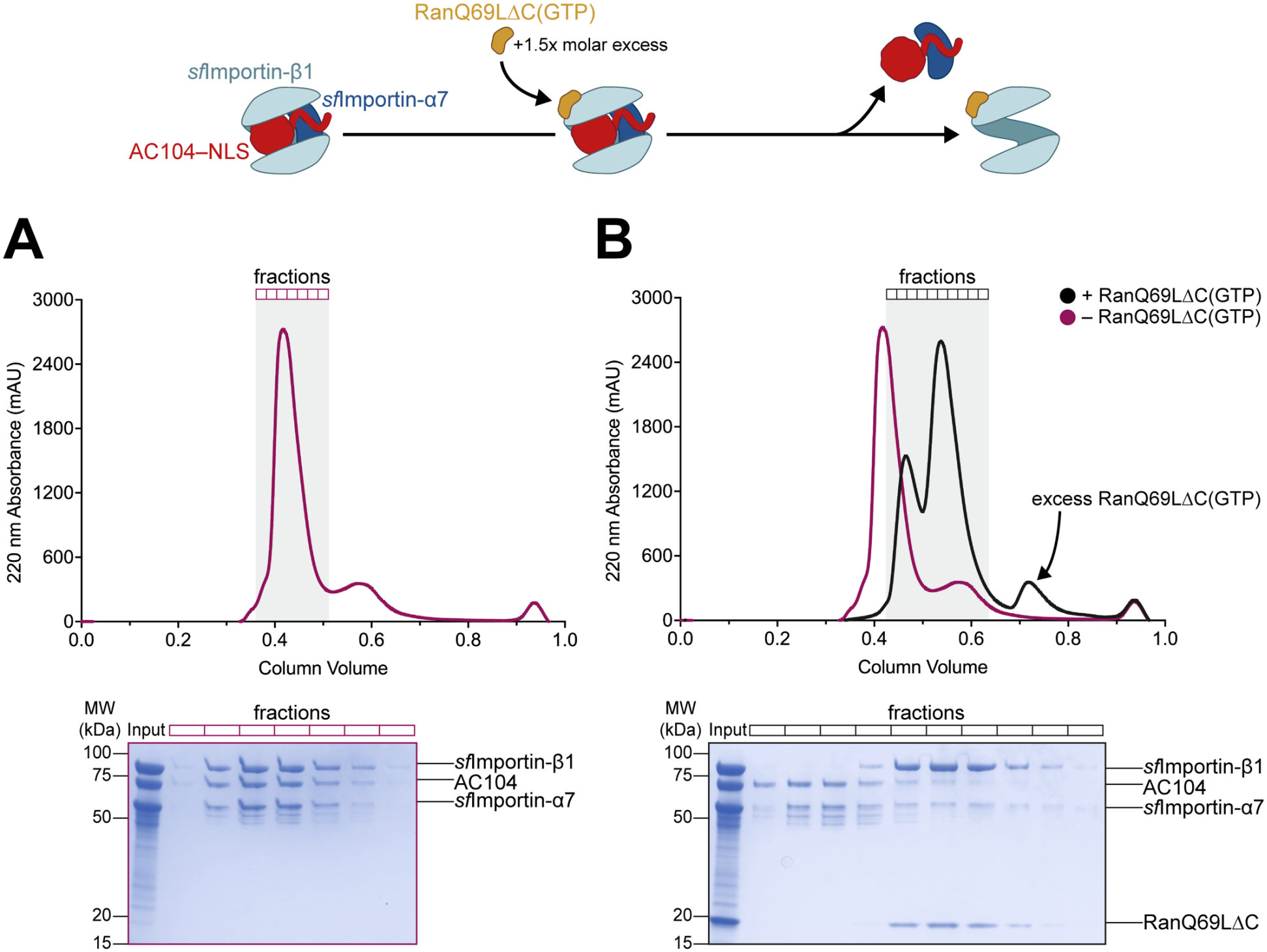
AC104 forms a ternary complex with *sf*Importin-α7 and *sf*Importin-β1, which can be dissociated by RanGTP. (*Top*) The schematic represents key steps in the canonical nuclear transport pathway. All SEC experiments were performed on a Superdex200 Increase 10/300 column. Peak fractions were collected and resolved by SDS-PAGE to visualize complex formation or dissociation. **(A)** Equimolar ratio (6.9 µM) of AC104, *sf*Importin-α7, and *sf*Importin-β1 formed a heterotrimeric complex (purple trace) on SEC. **(B)** The AC104·*sf*Importin-α7·*sf*Importin-β1 complex dissociates in the presence of 1.5-fold molar excess (10.4 µM) RanQ69LΔC, a GTP-locked Ran variant^44,45^ (black trace). To ensure the GTP-bound state of Ran, buffers were supplemented with 1 mM MgCl_2_ and 5 µM GTP. For comparison, the AC104·*sf*Importin-α7·*sf*Importin-β1 complex trace from **A** is overlaid (purple).

### AcMNPV capsid interaction with the NPC FG-phase is NTR-mediated

Having demonstrated *sf*Importin-α7/β1 association with the AC104 capsid protein, we next asked whether these same NTRs could stimulate partitioning of baculovirus capsids into the NPC FG-phase. To address this question, we employed a well-established FG-droplet assay that recapitulates the selective transport properties of the NPC central channel *in vitro*^46^. In this assay, a cohesive 52× FG-repeat peptide derived from Nup98 undergoes phase separation upon rapid dilution into aqueous buffer. Analogous to the NPC permeability barrier, the resulting FG-droplets exclude large inert molecules unless accompanied by NTRs. Partitioning into these droplets can be directly assessed by fluorescence microscopy (Fig. S11). To confirm the exclusion properties of FG-droplets, we used sinGFP4a, a super-inert GFP variant previously demonstrated as highly FG-phobic^47^. To test baculovirus capsids for their ability to interact with FG-phase droplets, we purified AcMNPV mCherry-labeled capsids (termed “vAc-3mC”)^25^. These capsids co-incorporate wild-type and mCherry-labeled versions of the VP39 capsid protein into their helical cylinder (Fig. S12A-B) and have previously been demonstrated to productively traverse the nuclear barrier and support viral replication^25,27,35^. Prior to the FG-droplet assay, we confirmed by negative-stain TEM that vAc-3mC capsids could be isolated similarly to wild-type capsids, retaining their characteristic morphological features and encapsulated viral genome (Fig. S12C).

When FG-droplets were incubated with vAc-3mC capsids, no interaction was observed (Fig. 5, *condition 1*). Similarly, capsids did not interact with FG-droplets following incubation with either *sf*Importin-α7 or *sf*Importin-β1 individually (Fig. 5, *conditions 2 and 3*). For each experimental condition, very small amounts of vAc-3mC capsid were used (∼50 pM), such that mCherry signal from capsids would be undetectable under our imaging parameters unless capsids were strongly enriched at droplets. Strikingly, upon co-incubation of capsids with both *sf*Importin-α7 and *sf*Importin-β1, vAc-3mC capsids readily decorated the periphery of droplets (Fig. 5, *condition 4*). Consistent with the recognized sensitivity of NTR–cargo complexes to RanGTP, the observed capsid association could be disrupted in the presence of RanQ69LΔC(GTP) (Fig. 5, *condition 5*).

**Figure 5.**
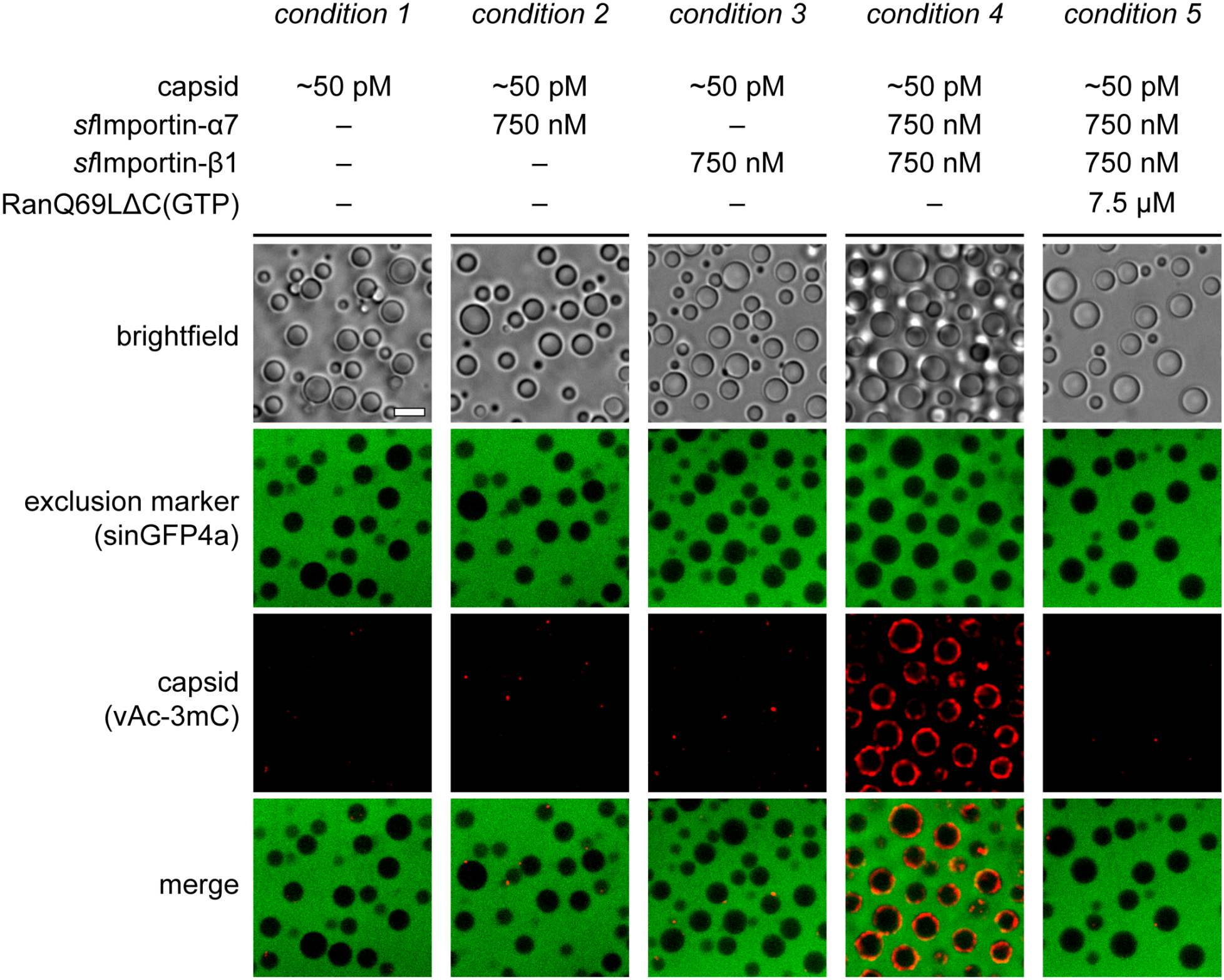
AcMNPV capsids interact with reconstituted FG-phases in an NTR-dependent manner. Droplets exclude inert fluorescent proteins (i.e. sinGFP4a, a super-inert GFP variant). mCherry-labeled baculovirus capsids (vAc-3mC) do not interact with FG-phase droplets on their own (*condition 1*) nor in the presence of *sf*Importin-α7 (*condition 2*) or *sf*Importin-β1 (*condition 3*) when individually added. Red fluorescent protein (RFP) signal is not expected unless capsids form a specific interaction with FG-phase droplets. In the presence of both *sf*Importin-α7 and *sf*Importin-β1, vAc-3mC capsids readily decorate the periphery of FG-phase droplets (*condition 4*). Where used, each NTR is present at a 90:1 molar ratio of NTR to capsid NLS motifs (168 motifs per capsid). Addition of 10-fold molar excess RanQ69LΔC(GTP), in the presence of 1 mM MgCl_2_ and 100 µM GTP, abolishes the interaction between vAc-3mC and FG-phase droplets (*condition 5*). All RFP-channel images are displayed with identical brightness/contrast settings. Scale bar: 5 µm.

To determine whether RanGTP could actively disassemble an established capsid–FG-droplet interaction, we performed a time course experiment in which RanQ69LΔC(GTP) was introduced following confirmed vAc-3mC capsid association with FG-droplets (Fig. 6). mCherry signal at FG-droplets was then monitored over 45 min and compared to a buffer-matched control. At each measured timepoint after RanQ69LΔC(GTP) addition, we observed a statistically significant reduction in mCherry signal at FG-droplets relative to the control (Fig. 6B). By 45 min, the mean signal had decreased by 51.8% ± 6.4% (SD) in the presence of RanQ69LΔC(GTP), compared with 22.5% ± 3.5% (SD) in the control (p ≤ 0.001). Collectively, our findings demonstrate that the capsid interaction with FG-phase droplets is NTR-dependent and retains the Ran-dependent release mechanism expected of NTR cargo *in vitro*.

**Figure 6.**
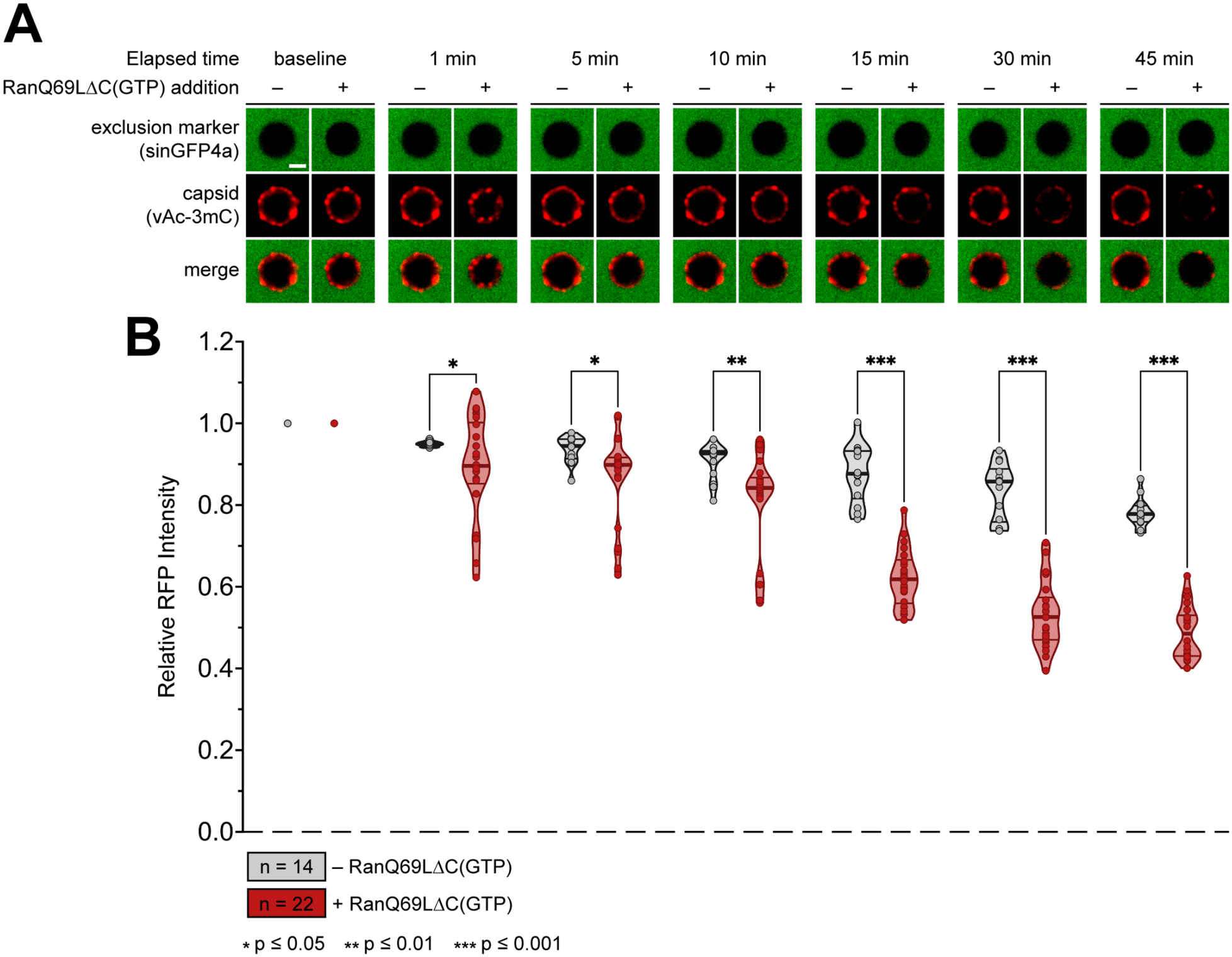
GTP-locked Ran disrupts AcMNPV capsid association with FG-phase droplets. FG phase droplets were pre-incubated with vAc-3mC capsids (∼50 pM) for 1 h in the presence of 750 nM *sf*Importin-α7, 750 nM *sf*Importin-β1, 1 mM MgCl_2_, and 100 µM GTP. RanQ69LΔC(GTP) (7.5 µM final concentration) or an equivalent volume of buffer was then added to their respective samples. “Baseline” images were acquired immediately before RanQ69LΔC(GTP) or buffer addition. **(A)** Representative images of vAc-3mC capsids associated with FG-phase droplets at the indicated timepoints, with or without RanQ69LΔC(GTP). The same droplets are shown over time for each condition. RFP-channel images are displayed with identical brightness/contrast settings. Scale bar: 2 µm. **(B)** Mean RFP fluorescence intensity at droplets was quantified at six timepoints (1, 5, 10, 15, 30, 45 min) after addition of RanQ69LΔC(GTP) (red; n = 22 droplets) or buffer (grey; n = 14 droplets). Per timepoint, the intensity of each droplet was normalized to its baseline intensity. Violin plots show the distribution of intensity values, with the median and interquartile range indicated. Conditions were compared at each timepoint using unpaired t-tests with Welch’s correction (*p ≤ 0.05; **p ≤ 0.01; ***p ≤ 0.001).

## Discussion

Viruses that seek to co-opt host nuclear machinery for propagation in non-dividing cells have evolved mechanisms to facilitate their own nuclear import via the NPC. Given the substantial size of viral capsids relative to most endogenous macromolecular cargo, this process offers a unique lens for uncovering novel transport mechanisms – informing our understanding of both NPC biology and viral infection. Viruses that traverse the NPC intact, yet are historically considered too large for NTR-mediated passage are particularly instructive targets. Within this cohort are HIV-1 and baculoviruses. Whereas HIV-1 bypasses classical NTR-mediated import and instead exploits direct capsid–FG interactions to cross the pore^17,18^, the import mechanism of baculoviruses has remained largely unresolved. Here, we show that the AcMNPV capsid protein AC104, localized exclusively at the capsid poles, harbors functional NLS motifs that recruit NTRs to engage the NPC FG-phase. Unlike viral capsids with uniformly distributed surface proteins, the concentration of AC104 and its NLS motifs at the AcMNPV capsid poles enables localized NTR recruitment without increasing the effective capsid diameter beyond 60 nm – representing a mechanistically distinct strategy for nuclear entry of viral capsids within this size regime. To our knowledge, this work describes the largest viral capsid to exploit the NTR transport pathway and cross the NPC intact.

Although we demonstrate that the baculovirus capsid interacts with NTRs to engage the NPC FG-barrier, the mechanism by which the capsid fully transits the pore remains a separate question. The central problem is twofold: how does the ∼250-nm-long capsid cylinder traverse the FG-barrier, and what provides the driving force for this process? While the capsid poles are rich in functional NLS motifs, the capsid cylinder, built exclusively from copies of the VP39 protein, lacks surface-exposed NLS motifs entirely. Furthermore, the exposed VP39 surface is uniformly negatively charged (Fig. S13), a property well-conserved across baculovirus species^40^ but electrostatically unfavorable for FG-interaction^47^. For comparison, the HIV-1 capsid, which forms favorable interactions with the NPC FG-phase during nuclear import, maintains an exterior surface enriched in FG-attracting residues while internally burying its charged, FG-repelling residues^48^. The unfavorable surface properties of the baculovirus capsid cylinder likely explain why we only observe surface decoration of FG-droplets by baculovirus capsids, rather than the full partitioning observed for canonical NTR cargoes or HIV-1 capsid-like particles^17,48^. We interpret our results as evidence that while NTR decoration of the capsid poles is sufficient to confer FG-phase recognition, the electrostatic properties of the VP39 cylinder constrain full phase entry. Interestingly, apparent displacement of the NPC FG-barrier during AcMNPV capsid translocation has previously been observed by thin-section TEM^28^. This would be consistent with a scenario in which the negatively charged cylinder is passively excluded from, and perhaps transiently displaces, the FG-meshwork.

If engagement of the FG-phase by the capsid poles is necessary but not sufficient for transit, what provides the directional driving force? Actin polymerization is a plausible candidate, given its documented contribution to baculovirus nuclear entry^25,27^. Previously, *Ohkawa et al*.^25^ showed that baculovirus capsids harness the force of actin polymerization, initiated by the viral P78/83 protein and the host Arp2/3 complex, to move through the cytoplasm of insect cells and collide with the nuclear periphery. Notably, capsids did not immediately enter the nucleus upon contact. Instead, they dwelt at the NE for ∼3 min while actin continued to polymerize from the docked capsid and generate substantial mechanical force. The authors interpreted this delay as a spatiotemporal search required for capsids to first locate and then passage NPCs, with reporter assays in the same study indirectly supporting a role for actin in timely nuclear entry. *Au et al*.^27^ later tested this role more directly: disrupting actin polymerization reduced nuclear accumulation of capsids in both permeabilized and transduced HeLa cells, and thin-section TEM of transduced cells treated with an Arp2/3 inhibitor revealed capsids attached to the NE but none in the nucleus. *Au et al*. therefore proposed that actin propels capsids into the nucleus. Based on these studies, we suggest that NE engagement and translocation are separable steps, with actin contributing primarily to the latter. However, while actin may supply force, the mechanism by which productive NPC engagement is achieved during the capsid dwell period at the NE remains unexplained.

This choreography is consistent with the NTR-mediated engagement between the baculovirus capsid and NPC FG-phase described here. To account for it, we propose a two-step model (Fig. 7), in which NPC engagement and translocation are driven by distinct biophysical mechanisms. In the first step, capsids collide with the NE, where continued actin polymerization sustains mechanical force against the NE while NTR-NPC engagement is consolidated at the leading capsid pole. Although AC104 NLS motifs are symmetrically distributed at both poles, localization of the P78/83 actin nucleation-promoting factor to the capsid base^39^ suggests that the apical head serves as the obligate leading pole during nuclear approach and initial interaction with the pore. In the second step, rather than the VP39 capsid cylinder, which lacks surface-exposed NLS motifs, being passively excluded from the FG-meshwork, the mechanical force supplied by actin polymerization may allow the negatively charged cylinder surface to actively repel and transiently displace the meshwork. This displacement would enable opening of a channel through which actin propulsion drives the capsid forward. The FG-repulsive properties of the VP39 cylinder may thus substantially lower the energy required for NPC transit. Unlike canonical cargo, capsids could in principle use this actin-based propulsion to substitute for the directionality normally supplied by the Ran gradient during nuclear translocation, consistent with the demonstrated Ran-independent import of AcMNPV capsids^27^.

**Figure 7.**
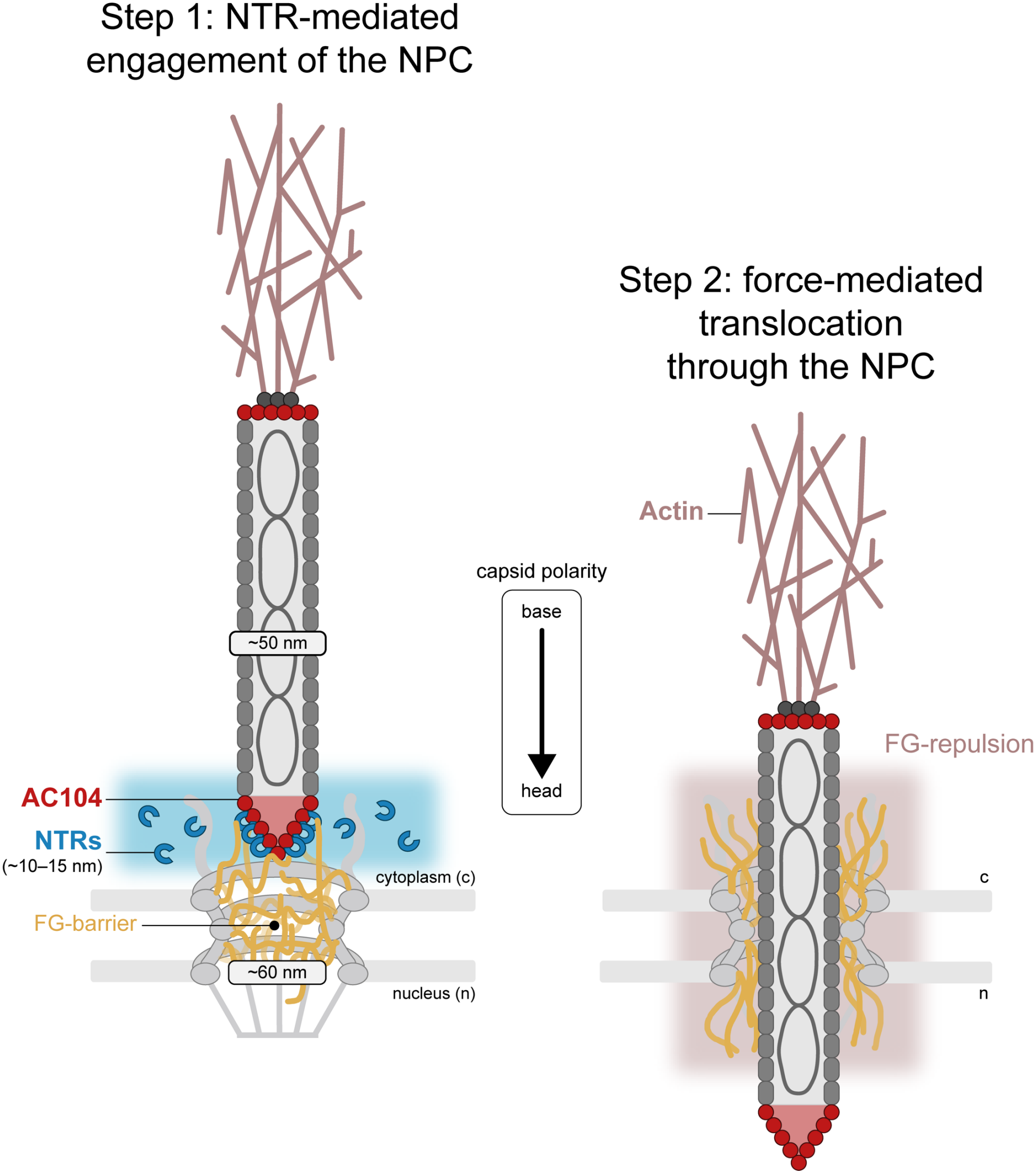
The AcMNPV capsid uses a biphasic mechanism to engage and subsequently translocate through the NPC. In step 1, NTR (blue) localization to the capsid apical head enables engagement of the FG-barrier without increasing the effective diameter of the baculovirus capsid (∼50 nm) beyond that of the NPC central channel (∼60 nm). AC104 (red) is present at both capsid poles; however, actin polymerization at the base biases the orientation of the capsid during navigation to the nuclear periphery (black arrow), establishing the head as the initial interactor with the FG-barrier. In step 2, continued actin polymerization at the base propels the docked capsid through the pore, while the VP39 cylinder, devoid of surface-exposed NLS motifs, exploits its negatively charged, FG-phobic surface to displace the FG-barrier.

Here we show that the *Alphabaculovirus* AcMNPV uses surface-exposed NLS motifs on its capsid protein, AC104, to interact with the NPC FG-phase. Interestingly, AC104 homologs are absent from beta-, gamma-, and deltabaculoviruses, raising the question of how other baculovirus genera achieve nuclear import. Because no structural data exists for the capsids of these other genera, it remains unknown whether compositional differences could allow alternate capsid proteins to fulfill the same role AC104 plays for alphabaculoviruses, or whether divergent species have evolved distinct mechanisms for nuclear entry altogether. In support of the latter possibility, docking of the *Betabaculovirus* Trichoplusia ni granulovirus (TnGV) at the nuclear pore with partially or completely empty capsids has been previously observed^49^, suggesting that members of this genus may directly inject their genomes through the pore rather than translocating an intact capsid. Notwithstanding, the mechanism described here for alphabaculoviruses offers a new conceptual framework for understanding how capsids operating near the NPC size threshold can exploit the NTR machinery through spatially restricted, rather than globally distributed, surface interactions.

Owing in part to their large cargo capacity, ease of production, and favorable safety profile in mammalian cells, baculoviruses are attractive candidate vectors for human gene delivery^22–24^. Current efforts to improve baculovirus transduction of mammalian cells have focused largely on envelope engineering to enhance cell entry, endosomal escape, and complement resistance^50–53^. However, in non-dividing cells, where the NE remains intact, the need for capsid translocation through the NPC creates a barrier for gene delivery^12,13,54^. Our finding that baculovirus capsid engagement with the NPC FG-barrier is mediated by NTRs may offer a complementary avenue for improving transduction efficiency in non-dividing cells through engineering of the NTR–capsid interaction.

## Materials and methods

### Generation of budded virions

Wild-type ‘vAc-WT’ AcMNPV was produced from the DH10αBacY parental bacmid strain and contains a yellow fluorescent protein (YFP) reporter under control of the polyhedrin (*polh*) promoter to monitor infection progression. The reporter is expressed as soluble YFP and is not incorporated into BVs or capsids. The ‘vAc-3mC’ AcMNPV variant was derived from the WOBpos parental bacmid strain as previously described^25^. Briefly, the vAc-3mC genome contains a second copy of the *vp39* gene with a 3’ fusion to three tandem copies of mCherry, resulting in stochastic co-incorporation of both wild-type VP39 and a VP39-3×mCherry fusion protein into the viral capsid.

To propagate vAc-WT or vAc-3mC BVs, Sf21 insect cells (1 × 10^6^ cells/mL) were inoculated with virus at a multiplicity of infection (MOI) <1. Cultures were maintained (1 × 10^6^ cells/mL) in ESF 921 medium (Expression Systems) at 27 °C, 100 rpm. BVs were harvested 48–72 h post-infection; the culture medium containing BVs was separated from insect cells by centrifugation at 240 ×g for 20 min. Productive infection was characterized by proliferation arrest, >90% cell viability, and a >10% increase in mean cell diameter, as determined using a CASY cell counter (OMNI Life Sciences). At harvest, vAc-WT– and vAc-3mC–infected cultures exhibited YFP and RFP fluorescence, respectively. BVs were either immediately processed or stored in the dark at 4 °C for future propagations.

### Budded virion purification

All steps were performed at 4 °C unless otherwise specified. Harvested culture medium containing AcMNPV vAc-WT or vAc-3mC BVs was pre-cleared by centrifuging at 3,000 ×g for 10 min, followed by filtration through a 0.45 µm PES membrane filter. The resulting supernatant was loaded into 38.5 mL Open-Top Thin-Wall Centrifuge Tubes, 25 × 89 mm (Beckman Coulter), and pelleted in an ultracentrifuge using a SW28 Swinging-Bucket Rotor (Beckman Coulter) at 38,000 ×g for 65 min. The supernatant was discarded and residual medium on the inner wall of the tubes was completely removed using a Kimwipe. The pellet, which appeared translucent white with a slight blue tint, was gently resuspended in the desired buffer for downstream applications. The resuspended pellet was either immediately used or flash-frozen in liquid nitrogen and stored at −80 °C. Successful BV purifications were validated by negative-stain TEM for presence of intact viral envelopes and capsid structure.

### Capsid purification

All steps were performed at 4 °C unless otherwise specified. All centrifugation steps were performed in a microcentrifuge unless otherwise specified. Pelleted vAc-WT or vAc-3mC BVs were resuspended in high salt buffer (10 mM HEPES/KOH pH 7.5, 500 mM KCl) to minimize clustering of capsids after removal of their envelope. The resuspension was adjusted to a final volume of 120 µL and standardized to a final optical density of 18 at 260 nm (A260) using a Nanodrop spectrophotometer (Thermo Scientific). The ratio of absorbance at 260 nm and 280 nm (A260/A280) was measured between 1.3 and 1.4.

Following resuspension, 500 units/mL of TurboNuclease (from *Serratia marcescens*; MilliporeSigma) was added to digest free nucleic acid. The mixture was subsequently centrifuged at 750 ×g for 2 min and the resulting supernatant was transferred to a fresh microcentrifuge tube. To perforate the BV envelope, 350 µM (1 mg/mL) melittin (≥85% purity; stored in 50 mM Tris/HCl pH 7.5 at RT, 50 mM NaCl) was added to the supernatant and incubated for 12 min at 37 °C with gentle agitation (300 rpm). Digitonin (stored in DMSO) was then added at a final concentration of 0.75 mg/mL for an additional 2.5 min at 37 °C (300 rpm) to release capsids from their envelopes. The final concentration of DMSO was kept below 0.5% (*v/v*). To stop the reaction, 300 µL of high salt buffer was added and mixed to homogeneity. The suspension was centrifuged in successive rounds at 750 ×g for 5 min; after each round, the supernatant was transferred to a fresh microcentrifuge tube until no visible pelleted debris remained. The remaining supernatant was centrifuged at 20,000 ×g for 45 min to sediment baculovirus capsids. The capsid pellet was gently resuspended in the desired buffer for downstream applications, followed by a final spin at 750 ×g for 10 s to remove any capsids that could not be resuspended. Resuspended capsids were stored in the dark at 4 °C and used within 72 h.

Final capsid yield was estimated by Nanodrop at 6.0 × 10^9^ – 2.5 × 10^10^ capsids per prep based on an assumed A260 of 1 equivalent to approximately 2.6 × 10^8^ baculovirus genomes/µL (430 pM). The final A260/A280 ratio per preparation was measured between 1.3 and 1.5. Successful capsid purifications were validated by negative-stain TEM for presence of intact capsid structure and packaged genome.

### Negative-stain TEM

4 µL of AcMNPV BVs or capsids at an A260 of 0.5–1.0 were applied to carbon film 200 mesh, Cu grids (Electron Microscopy Sciences) that were glow-discharged for 1 min at −15 mA using a PELCO easiGlow instrument (TED Pella). Excess liquid was manually blotted from grids 1 min after application using filter paper. Grids were washed three times in 25 µL droplets of MilliQ water followed by staining in 25 µL droplets of 2% (*w/v*) uranyl acetate solution for 10 s and again for 1 min. After each step, excess liquid was manually blotted away from grids. Grids were allowed to air-dry and stored at room temperature prior to imaging. Samples were imaged using a Tecnai G2 Spirit TWIN 120 kV (Thermo Scientific) transmission electron microscope.

### Cryo-EM sample preparation and data collection

3.5 µL of AcMNPV BVs at an A260 of 35 (suspended in high salt buffer) were applied to lacey carbon film 300 mesh, Au grids (Electron Microscopy Sciences) that were glow-discharged for 1 min at −15mA using a PELCO easiGlow instrument. Grids were blotted for 4 s (−2 blot force) and plunge-frozen in liquid ethane using a Vitrobot Mark IV (Thermo Scientific) at 4 °C, 100% humidity. Grids were screened on a Talos Arctica G2 (Thermo Scientific) for ice and sample quality prior to data collection.

Data collection was performed on a Titan Krios G3i (Thermo Scientific) 300 kV transmission electron microscope equipped with a BioQuantum K3 detector (Gatan, Inc.) (20 eV energy slit width) operating in counting mode. Two datasets were collected at a nominal magnification of 64,000× (1.34 Å/pixel). In dataset 1, 6,324 movies were collected in 57 frames with a 5.49 s total exposure time and 57.99 e^-^/Å^2^ total exposure on the specimen. Images were collected at a 0° tilt angle with nominal defocus values ranging from −0.03 to −2.5 µm. In dataset 2, 4,998 movies were collected in 57 frames with a 6.56 s total exposure time and 57.89 e^-^/Å^2^ total exposure on the specimen. Images were collected at a −20° tilt angle with nominal defocus values ranging from - 0.03 to −2.0 µm.

### Cryo-EM data processing

All data processing was performed using CryoSPARC *v4.7.1*^55–57^ (Fig. S2). Both dataset 1 and dataset 2 underwent separate patch motion correction and patch CTF estimation. Datasets exposures were then manually curated by setting maximum CTF (dataset 1: 8.0 Å, dataset 2: 8.5 Å) and full frame motion (dataset 1: 187 pixels, dataset 2: 203 pixels) cutoffs. Accepted micrographs from dataset 1 (5,605 micrographs) and dataset 2 (3,602 micrographs) were combined and particle picking and 3D reconstructions/refinements were performed individually for the capsid head, cylinder, and base as described below. Symmetry parameters used during data processing of capsid components are consistent with values reported in prior studies^38–41^.

#### Head

An initial set of 785 manually picked particles (636-pixel box size) was 2D classified and subsequently fed into Topaz^68^ for automated particle picking and extraction from the entire micrograph dataset. The resulting Topaz picks were 2D classified and used as a reference for a second round of Topaz picking, which, after extraction and 2D classification, ultimately yielded 6,952 particles. These particles were used to generate an ab-initio model with imposed C14 symmetry. A non-uniform refinement (C14 symmetry) was used to refine the ab-initio model to 6.12 Å resolution. Reference-based motion correction (RBMC) was then performed, using the non-uniform refinement volume to correct per-particle movement trajectories. During RBMC, particles located too close to the micrograph edge, as well as those in micrographs containing fewer than two particles, were removed, resulting in a final set of 4,634 particles. Following RBMC, particles were used to generate a second set of non-uniform refinements to reconcile symmetry mismatches in the capsid head: C2 symmetry (7.21 Å resolution; subsequently used to resolve the C2 DNA portal) and C14 symmetry (5.00 Å; subsequently used to resolve the C14 head and C21 crown sub-structures). Using the 7.21-Å C2 reconstruction, a mask was generated around the DNA portal using the Segger tool in Chimera^69^. Particle subtraction was then performed using the particles and alignments from the C2 non-uniform refinement and an inverse mask to remove all density outside the DNA portal from each particle image. Output particles were 2D classified to yield 3,256 particles. Particles were input into a non-uniform refinement, which used EMD-51803^38^ – lowpass filtered to 30 Å – as a reference volume. The resulting 7.62-Å volume was again segmented using Segger to generate a mask around the DNA portal, which was used in a final C2 local refinement to resolve the DNA portal to 6.78 Å resolution (Fig. S3). To locally refine the C14 and C21 portions of the capsid head, masks were generated from the 5.00-Å C14 refinement around each sub-structure. For the C14 head sub-structure, a second mask was generated around the viral genome and portions of the VP39 cylinder for particle subtraction. For the C21 crown, the inverse mask generated around this region was used for subtraction. Final local refinements were then performed for the C14 head and C21 crown sub-structures using their respective subtracted particles, Segger-generated masks, and imposed C14 or C21 symmetry. This yielded final reconstructions of the C14 head and C21 crown at 4.53 Å and 3.84 Å resolution, respectively (Fig. S3).

#### Cylinder

An initial set of 997 manually picked particles (640-pixel box size, 2× binned) was 2D classified and used as templates for automated filament tracing across the entire micrograph dataset. The resulting picks were 2D classified (2×), yielding 175,565 particles. These particles were used to generate an initial helical model without imposed symmetry. Particles were then re-extracted at a 686-pixel box size and a second helix refinement, with imposed helical (43 Å rise, −7° twist) and dihedral (D14) symmetry, was used to refine the initial 3D reconstruction to 3.90 Å resolution. RBMC was performed using the refined volume. During RBMC, particles located too close to the micrograph edge, as well as those in micrographs containing fewer than two particles, were removed, resulting in a final set of 174,851 particles. Following RBMC, particles were used to obtain a 3.51-Å helical refinement using the same symmetry parameters. To improve local resolution, a local refinement was performed using the resulting 3.51-Å 3D volume as a reference. Prior to local refinement, particle subtraction was performed using a mask to remove the viral genome and regions of the capsid cylinder close to the box edge. Concurrently, a mask was generated for the portion of the cylinder closest to the center of the box, which would be used for the local refinement. Both masks were generated by segmenting the cylinder volume in Chimera using the Segger tool. The final local refinement was run using the subtracted particles, Segger-generated mask, and previously used symmetry parameters to generate a final reconstruction for the capsid cylinder at 3.43 Å resolution (D14, 43.20 Å rise, −7.10° twist) (Fig. S4).

#### Base

An initial set of 785 manually picked particles (636-pixel box size) was 2D classified and subsequently fed into Topaz for automated particle picking and extraction from the entire micrograph dataset. The resulting Topaz picks were 2D classified and used as a reference for a second round of Topaz picking, which, after extraction and 2D classification, ultimately yielded 7,210 particles. These particles were used to generate an ab-initio model with imposed C14 symmetry. A non-uniform refinement (C14 symmetry) was used to refine the ab-initio model to 5.86 Å resolution. RBMC was then performed using the non-uniform refinement volume. During RBMC, particles located too close to the micrograph edge, as well as those in micrographs containing fewer than two particles, were removed, resulting in a final set of 4,829 particles. Following RBMC, particles were used to generate a second set of non-uniform refinements with different point group symmetries to reconcile symmetry mismatches in the capsid base: C7 symmetry (5.28 Å resolution; subsequently used to resolve the C7 plug) and C14 symmetry (4.62 Å resolution; subsequently used to resolve the C14 base sub-structure). Using the 5.28-Å C7 reconstruction, a mask was generated around the plug using the Segger tool in Chimera. Particle subtraction was then performed, using the particles and alignments from the C7 non-uniform refinement, with an inverse of this mask to remove all density outside the plug from each particle image. A final local refinement was run using the subtracted particles, the Segger-generated mask, and imposed C7 symmetry, yielding a final reconstruction of the plug at 3.88 Å resolution (Fig. S5). A similar procedure was used to locally refine the C14 base sub-structure to a final resolution of 4.31 Å (Fig. S5), with two key differences: the mask used for this local refinement was generated to encompass the entire capsid base, and particle subtraction was performed only to remove the viral genome and portions of the VP39 cylinder from each particle image.

#### AC104 protomer

Local refinement of the AC104 protomer was performed separately for the capsid head and base using parallel workflows. RBMC particles from the C14 non-uniform refinements of the head (4,634 particles) and base (4,829 particles) were symmetry expanded (C14), resulting in 64,876 and 67,606 particles, respectively. For each capsid pole, the C14 non-uniform refinement map was segmented using the Segger tool in Chimera to isolate a single AC104 protomer and generate a mask. Density outside the protomer was then removed by particle subtraction, using the inverse of this mask together with the symmetry-expanded particles and their alignments from the C14 non-uniform refinement. The subtracted particle and protomer mask were then used for a final local refinement without symmetry (C1). These final refinements yielding reconstructions of the AC104 protomer at 4.12 Å (head) and 3.91 Å resolution (base) (Fig. S8).

Post-processing for the following cryo-EM maps was performed using EMReady2^58^: head (C14 head, C21 crown, AC104 protomer), cylinder, base (C14 base, C7 plug, AC104 protomer). Post-processed maps were used to help generate *Fig. 2 and 3*. All maps and models were visualized using ChimeraX.

### Model building

A single atomic model of the AC104 protomer was built into and refined against the unsharpened local refinement maps from both the capsid head and base. As a starting model, chains H, I, and J from PDB 9H2J^38^ were rigid-body fit into the maps using ChimeraX. Residues absent from the template were manually built in Coot. The model was then iteratively real-space refined using a combination of Rosetta and Phenix. Further manual adjustments were made in Coot using both unsharpened and EMReady2 post-processed maps. The final atomic model was validated separately against the unsharpened head and base maps in Phenix (Table S1).

### Capsid co-pelleting assay

All steps were performed at 4 °C unless otherwise specified. Prior to use, Sf21 cells were maintained in ESF 921 medium at 27 °C, 100 rpm and kept in logarithmic phase growth with >95% cell viability, determined using a CASY cell counter. To harvest cytoplasmic cell lysate, Sf21 cells were pelleted at 800 ×g for 5 min. The cell pellet was washed twice by resuspending cells in 10 pellet volumes of a wash buffer (20 mM Tris/HCl pH 7.5 at RT, 150 mM NaCl), pelleting cells at 800 ×g for 3 min, and discarding the supernatant. After washing, the resulting pellet was resuspended in three pellet volumes of co-pellet buffer (20 mM Tris/HCl pH 7.5 at RT, 150 mM NaCl, 1× EDTA-free cOmplete protease inhibitor cocktail [MilliporeSigma]) supplemented with 50 units/mL of TurboNuclease. The cell suspension was incubated for 10 min, then manually homogenized in a Dounce tissue grinder using 15 strokes with a loose-fitting ‘Type A’ pestle followed by 25 strokes using a tight-fitting ‘Type B’ pestle. The homogenate was incubated for 15 min with intermittent gentle agitation. Following incubation, 1.6 pellet volumes of co-pellet buffer were added, and the homogenate was centrifuged at 2,000 ×g for 10 min to separate the soluble cytoplasmic fraction from pelleted nuclei and large debris. The cytoplasmic fraction was further centrifuged at 20,000 ×g for 45 min to obtain a final cytoplasmic lysate.

All vAc-WT capsids used in this assay were derived from the same BV starting material and purified as described above. Purified vAc-WT capsid pellets (approximately 5 µg of capsid per pellet) were directly resuspended in 100 µL of cytoplasmic cell lysate (containing approximately 200 µg of total protein). Samples were incubated at room temperature for 15 min with gentle agitation and then centrifuged at 20,000 ×g for 45 min to sediment vAc-WT capsids. Pellets were washed twice using co-pellet buffer, with the supernatant carefully removed after each wash to maintain pellet integrity. The final pellets were gently resuspended in 40 µL of co-pellet buffer, flash-frozen in liquid nitrogen, and stored at −80 °C prior to mass spectrometry analysis. In total, three technical replicates were generated.

### Mass spectrometry and data analysis

All samples generated from the capsid co-pelleting assay were processed identically. An SDC-based lysis buffer (1% *w/v* SDC, 100 mM TEAB pH 8.5, 40 mM CAA, 10 mM TCEP) was mixed 1:1 (*v/v*) with samples at 70 °C for 15 min. Proteins were digested with trypsin/LysC (1:100 *w/w*) dissolved in 100 mM TEAB pH 8.5 overnight at 37 °C with shaking, followed by a secondary 1 µg trypsin/LysC addition for 4 h at 37 °C. Peptides were desalted using StageTips^70^, dried under vacuum, and resuspended in 0.2% (*v/v*) formic acid in MS-grade water.

LC-MS/MS was performed on an Orbitrap Exploris 480 mass spectrometer (Thermo Scientific) coupled to an EasyLC 1200 (Thermo Scientific) with an Aurora Ultimate XT25 column (75 µm × 25 cm, 120 Å; IonOpticks). Peptides were separated at 400 nL/min, 30 °C, over a gradient of 1– 25% B (46 min), 25–40% B (14 min), 40–95% B (3 min), 95% B (7 min), where A = 0.1% (*v/v*) formic acid in water and B = 0.1% (*v/v*) formic acid in 80% (*v/v*) acetonitrile. The MS was operated in positive mode with an ion source temperature of 270 °C, MS1 spectra were acquired at 120,000 resolution (m/z 400–1000). DIA-mode MS2 spectra were acquired at 30,000 resolution with 20 m/z isolation windows and 30% HCD collision energy.

Proteome data were analyzed using DIA-NN 2.0^71^ in library-free mode against a combined AcMNPV (UP000008292) and *S. frugiperda* (UP000829999) FASTA database. The resulting quantitative protein data were analyzed as described in *Schulte et al.*^72^. Mean protein abundance values for all identified protein hits were calculated across replicates (Fig. 1B). All data were plotted using Prism (GraphPad Software).

### Recombinant protein expression

All recombinant protein constructs used in this study are detailed in *Table S5*. IBB-sinGFP4a plasmid DNA was generously provided by D. Görlich (Max Planck Institute for Multidisciplinary Sciences, Göttingen, Germany) (pDG2894^47^). Each protein construct contains an N-terminal poly-His fusion tag for Ni(II)-chelate affinity purification.

Proteins were expressed in *Escherichia coli* LOBSTR-RIL(DE3)^73^ (Kerafast) cells cultured at 37 °C in LB medium supplemented with 0.4% (*w/v*) glucose. Culture density was monitored using a DU 800 Spectrophotometer (Beckman Coulter). At an OD600 of 0.6–0.8, expression was induced with 200 µM IPTG at 18 °C for 16 h. Cells were harvested by centrifugation at 6,080 ×g for 6 min at 4 °C.

### Protein purifications

All steps were performed at 4 °C unless otherwise specified. Cell pellets were resuspended in lysis buffer (50 mM Tris/HCl pH 7.5 at RT, 500 mM NaCl, 40 mM imidazole, 5 mM *β*ME) supplemented with 1 mM PMSF and 4 units/mL of TurboNuclease. Lysate was cleared at 11,860 ×g for 30 min and transferred to Ni Sepharose 6 Fast Flow beads (Cytiva) for 1 h. Following immobilization, the beads were washed three times with lysis buffer.

*AC104, sfImportin-α7, sfImportin-β1, RanQ69LΔC(GTP), IBB-sinGFP4a, sinGFP4a, mCherry:* proteins were eluted via on-bead cleavage of their His_14_-bdSUMO tag with bdSENP1 protease (1:1000 *w/w* protease:protein) for 1.5 h in a buffer containing 20 mM Tris/HCl pH 7.5 at RT, 150 mM NaCl, 5 mM *β*ME.

*AC104, sfImportin-α7, sfImportin-β1, RanQ69LΔC(GTP):* to remove residual nucleic acid contamination from elutions, proteins were incubated overnight with 6 units/mL TurboNuclease and further purified via SEC using a Superdex200 column (Cytiva) equilibrated in SEC buffer (20 mM Tris/HCl pH 7.5 at RT, 150 mM NaCl, 1 mM DTT). For all steps following on-bead cleavage, RanQ69LΔC was maintained in the GTP-bound state by supplementing all buffers with 1 mM MgCl_2_ and 5 µM GTP. Final A260/A280 ratios for AC104, *sf*Importin-α7, and *sf*Importin-β1 were measured at 0.6; the ratio for RanQ69LΔC(GTP) was 0.9.

#### hsImportin-β1

Protein was eluted from the beads with six column volumes of a buffer containing 50 mM Tris/HCl pH 7.5 at RT, 150 mM NaCl, 250 mM imidazole, 5 mM *β*ME. To cleave the N-terminal His_6_-SUMO-3C tag, 3C protease (1:100 *w/w* protease:protein) was added to the nickel eluate. Subsequently, the protein was dialyzed overnight in SnakeSkin Dialysis Tubing (Thermo Scientific) against SEC buffer supplemented with 100 µM EDTA. The following day, the protein was loaded onto a Superdex200 Increase column equilibrated in SEC buffer.

All purified proteins were flash-frozen in liquid nitrogen and stored at concentrations >1 mg/mL at −80 °C. Protein purity was verified by SDS-PAGE.

### Size exclusion chromatography co-elution experiments

All steps were performed at 4 °C. Proteins were mixed at equimolar ratios (6.9 µM each), with the exception of RanQ69LΔC(GTP), which was used in 1.5-fold molar excess (10.4 µM). Protein mixtures were incubated for 1 h with gentle agitation to promote complex formation. All incubations and SEC runs were performed in SEC buffer. For samples involving RanQ69LΔC, SEC buffer was supplemented with 1 mM MgCl_2_ and 5 µM GTP to maintain the GTP-bound state.

SEC was performed by applying 500 µL of clarified sample to a Superdex200 Increase 10/300 GL column (Cytiva) at a flow rate of 0.5 mL/min. Protein elution was monitored by UV absorbance at 220, 260, and 280 nm. Peak fractions were collected in 0.5 mL increments and analyzed by SDS-PAGE to confirm co-elution. SEC data was plotted using Prism.

### Formation of FG-phase condensates

FG-peptides were purified as described in *Schmidt et al.*^74^ with minor modifications. Briefly, poly-histidine tagged FG-peptides were purified using Ni Sepharose 6 Fast Flow beads in denaturing buffer (7 M Urea, 50 mM Tris pH 7.5 RT, 300 mM NaCl, 40 mM imidazole, 1 mM PMSF, 4 units/mL TurboNuclease). Peptides were eluted from the beads with denaturing buffer containing 250 mM imidazole. The eluate was concentrated and buffer exchanged into storage buffer (4 M Guanidine HCl, 20 mM Tris pH 7.5 RT, and 100 µM EDTA) using a PD-10 desalting column (Cytiva). FG-peptide stock was stored at 4 °C.

FG-phase droplets were generated by 1:10 (*v/v*) shock-dilution of denatured FG-peptides into room temperature phase buffer (20 mM Tris/HCl pH 7.5 at RT, 250 mM NaCl) to induce phase separation.

### FG-phase assay

All steps were performed at room temperature. Assay samples (30 µL) were prepared by mixing 7.5 µL of FG-phase droplets with 22.5 µL of phase buffer (20 mM Tris/HCl pH 7.5 at RT, 250 mM NaCl) supplemented with the indicated proteins. For all conditions in *Fig. 5*, samples contained 50 pM vAc-3mC capsids (purified as described above) and 4.5 µM sinGFP4a. Where indicated, *sf*Importin-α7 and/or *sf*Importin-β1 were added to a final concentration of 750 nM each, representing a 90:1 molar ratio of each NTR to vAc-3mC NLS motifs (168 motifs per capsid). For conditions requiring RanQ69LΔC(GTP), 7.5 µM RanQ69LΔC(GTP), 1 mM MgCl_2_, and 100 µM GTP were added. NTRs and RanQ69LΔC(GTP) were pre-incubated with vAc-3mC capsids for 15 min prior to combining with FG-phase droplets. Control experiments (Fig. S11) used 1 µM each of mCherry, IBB-sinGFP4a, and/or *hs*Importin-β1.

Final assay samples were transferred to collagen-coated 18-well µ-slides (Ibidi) that were blocked for at least 30 min with 1 mg/mL BSA. FG-droplets were allowed to settle on slides for 1 h prior to imaging. Imaging was performed using an IXplore Spin inverted spinning-disk confocal microscope equipped with a 60× UPlanSApo (1.30 NA) oil-immersion objective (Olympus). Fluorescence signals for sinGFP4a and mCherry were acquired using 488 nm and 561 nm excitation wavelengths, respectively. Acquisition settings for each channel were held constant across experiments to enable direct comparative analysis.

For the time course experiment in *Fig. 6*, assay samples were prepared as described above. Samples contained 50 pM vAc-3mC capsids, 750 nM *sf*Importin-α7, 750 nM *sf*Importin-β1, and 4.5 µM sinGFP4a in phase buffer supplemented with 1 mM MgCl_2_ and 100 µM GTP. After FG-phase droplets settled on slides for 1 h, a baseline image was acquired in a selected field of view (FOV). Immediately following baseline acquisition, 1.4 µL RanQ69LΔC(GTP) was added into the sample well without mixing to a final concentration of 7.5 µM. Images were subsequently acquired at 1, 5, 10, 15, 30, and 45 min timepoints post-addition within the same FOV and using identical acquisition settings. An identical time course was separately prepared and performed with a buffer control in which the sample well received 1.4 µL phase buffer supplemented with 1 mM MgCl_2_ and 100 µM GTP.

### FG-phase assay analysis and quantification

Images were imported into Fiji^75^ as raw 16-bit files. For visual comparison of vAc-3mC signal within experiments (Fig. 5, 6 and Fig. S11), all images acquired in the RFP channel (561 nm excitation wavelength) were displayed using a single set of brightness/contrast values applied uniformly across all conditions. All quantitative measurements were performed on unmodified raw data.

To quantify the effect of RanQ69LΔC(GTP) addition during the time course experiment (Fig. 6), RFP signal intensity was tracked across timepoints for 22 droplets in the ‘+ RanQ69LΔC(GTP)’ condition and 14 droplets in the ‘– RanQ69LΔC(GTP)’ control. Droplets in each condition were taken from a single representative FOV. For each droplet, mean RFP intensity was calculated within a manually defined boundary, which was applied consistently across timepoints. To correct for RFP autofluorescence of FG-phase droplets, we measured mean RFP intensity of eight droplets from a separate control well containing only FG-phase droplets and phase buffer supplemented with 1 mM MgCl_2_ and 100 µM GTP, imaged under the same conditions as the experimental samples. The average of these eight values was subtracted from all raw droplet intensity measurements before normalization. Autofluorescence-subtracted intensity for each droplet (I) at each timepoint (*t*) was then normalized to its own baseline value (I*_t_* / I_baseline_).

Mean RFP intensity values were plotted in Prism as violin plots showing median and interquartile ranges, and statistical significance between experimental and control groups at each timepoint was assessed using unpaired t-tests with Welch’s correction.

### Artificial intelligence disclosure

Preparation of this manuscript was assisted by an AI language model (Claude Sonnet *v4.6–v5.5*, Anthropic) to edit grammar, sentence structure, word choice, and logical flow. All scientific data, experimental design, interpretations, and conclusions are exclusively the authors’ own.

## Supplemental material summary

Fig. S1 shows pelleted AcMNPV capsid inputs used for LC-MS/MS analysis. Fig. S2 shows the cryo-EM workflow for reconstruction of the AcMNPV capsid. Fig. S3 shows cryo-EM reconstruction of the AcMNPV capsid head. Fig. S4 shows cryo-EM reconstruction of the AcMNPV capsid cylinder. Fig. S5 shows cryo-EM reconstruction of the AcMNPV capsid base. Fig. S6 shows diffuse density at the base of the AcMNPV capsid. Fig. S7 shows internally buried NLS motifs within the intact AcMNPV capsid. Fig. S8 shows local refinement of the AC104 protomer at the capsid head and base. Fig. S9 shows the AC104 NLS motifs are conserved across *Alphabaculovirus* species. Fig. S10 shows SEC traces of key proteins and complexes in co-elution experiments. Fig. S11 shows FG-droplets recapitulate transport properties of the NPC FG-phase *in vitro*. Fig. S12 shows properties of the vAc-3mC AcMNPV capsid. Fig. S13 shows the exterior-facing electrostatic surface potential of the AcMNPV capsid. Table S1 shows cryo-EM data collection, refinement, and validation statistics. Table S2 shows *S. frugiperda* importins identified during the capsid co-pelleting assay. Table S3 shows AcMNPV capsid proteins harboring NLS motifs. Table S4 shows AC104 *Alphabaculovirus* sequences. Table S5 shows proteins used within this study.

## Data availability statement

The atomic model of the AC104 protomer has been deposited in the RCSB Protein Data Bank under the accession code 40MF. Cryo-EM maps have been deposited in the Electron Microscopy Data bank under the following accession codes: AC104 protomer – head (EMD-90275), AC104 protomer – base (EMD-90603), C2 DNA portal (EMD-90667), C14 head (EMD-90705), C21 crown (EMD-90706), VP39 cylinder (EMD-90707), C7 plug (EMD-90708), C14 base (EMD-90709). Source data files containing the fully uncropped and unedited SDS-PAGE images used in *Fig. 4* and *Fig. S10* are included with this paper. All other data is available from the corresponding authors upon reasonable request.

## Acknowledgements

We thank S. Vos (Massachusetts Institute of Technology, Cambridge, MA) for assistance with insect cell culture and reagents. We thank B. Lamason (Massachusetts Institute of Technology, Cambridge, MA) for use of their confocal microscope. We thank D. Görlich (Max Planck Institute for Multidisciplinary Sciences, Göttingen, Germany) for providing the IBB-sinGFP4a plasmid DNA used for this study. We thank B. Linnehan (Massachusetts Institute of Technology, Cambridge, MA) and J. Rush (Massachusetts Institute of Technology, Cambridge, MA) for their technical assistance with LC-MS/MS experiments. Cryo-EM specimens were prepared, and data was collected at the Cryo-EM facility at MIT.nano, including use of the Talos Arctica gifted by the Arnold and Mabel Beckman Foundation. We thank S. Sterling (Massachusetts Institute of Technology, Cambridge, MA) for their facility support at MIT.nano.

## Author contributions

*Constantine Petridis*: conceptualization, data curation, formal analysis, investigation, methodology, project administration, resources, validation, visualization, writing – original draft, writing – review & editing; *Amy Wei-Lun Tsai*: data curation, investigation, validation, writing – review & editing; *Rita Anoh*: investigation, resources, writing – review & editing; *Nicholas A. Swanson*: data curation, investigation, validation, writing – review & editing; *Matthew J. Dunn*: investigation, resources, writing – review & editing; *Taro Ohkawa*: resources, writing – review & editing; *Fabian Schulte*: data curation, formal analysis, investigation, resources; *Matthew D. Welch*: funding acquisition, resources, writing – review & editing; *Thomas U. Schwartz*: conceptualization, funding acquisition, methodology, project administration, resources, supervision, validation, writing – review & editing.

This work was funded by the National Institutes of Health R35-GM141834 (to T.U.S.) and R35-GM127108 (to M.D.W.).

---

**Figure S1.**
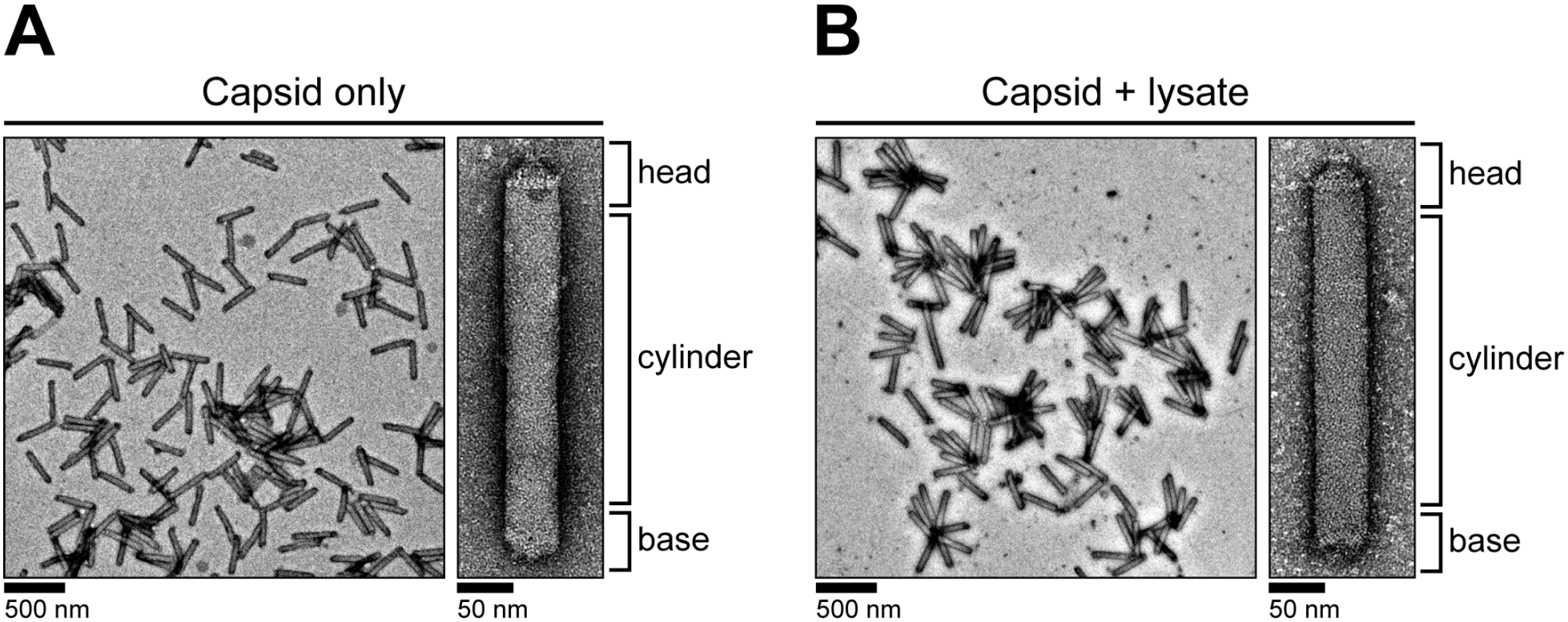
Pelleted AcMNPV capsid inputs used for LC-MS/MS analysis. Representative negative-stain electron micrographs depicting baculovirus capsids co-pelleted with buffer only (**A**) or insect cell cytoplasmic lysate (**B**). Capsids remained intact and maintained their apical head, cylinder, and base in both samples (**A, B**).

**Figure S2.**
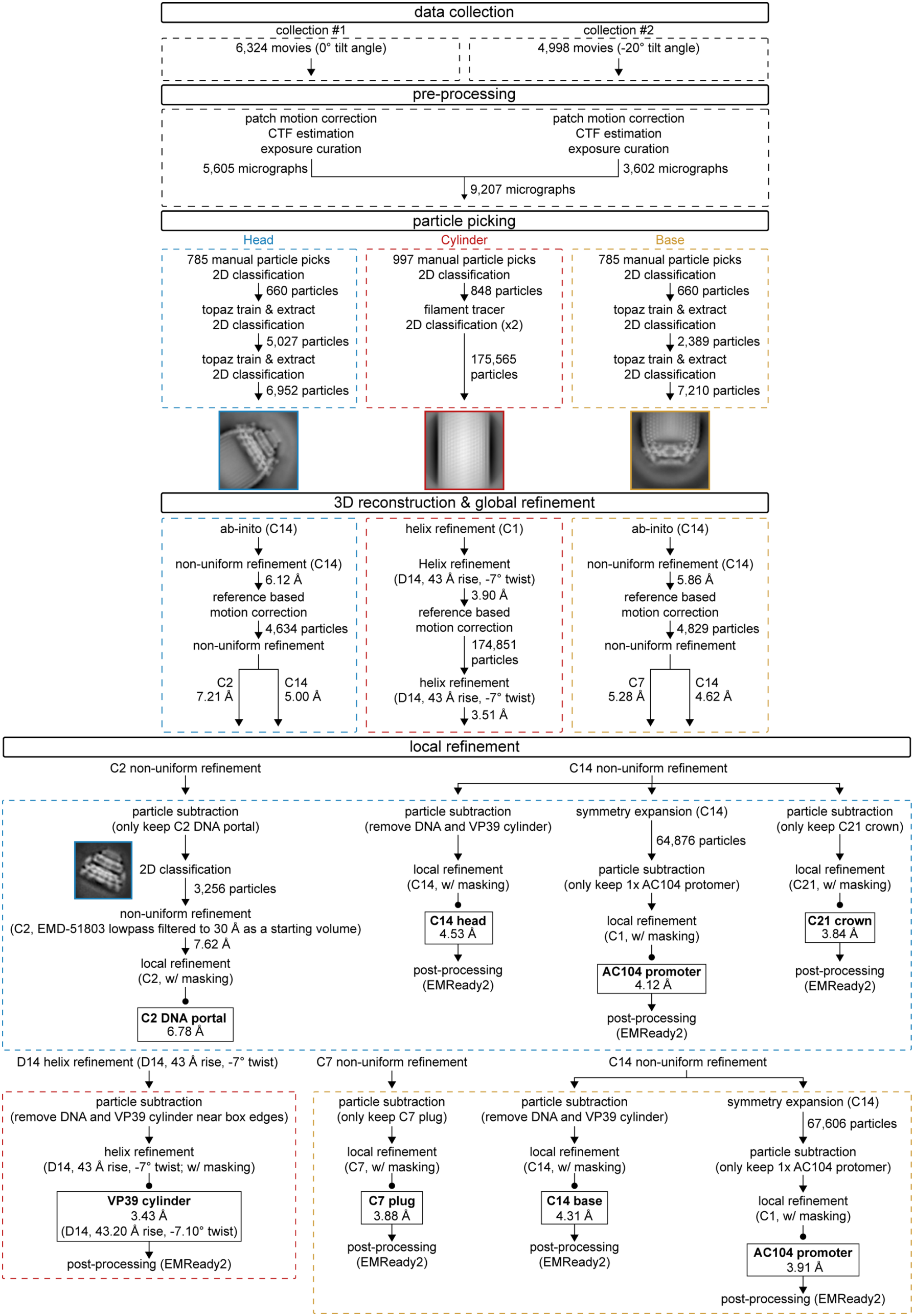
Cryo-EM workflow for reconstruction of the AcMNPV capsid. All steps of the pipeline were performed using CryoSPARC^55–57^. Processing is grouped by capsid head (blue), cylinder (red), and base (yellow). Representative 2D class averages, particle numbers, symmetry operations, and gold-standard Fourier shell correlation (GSFSC) resolutions are annotated, where applicable. Terminal reconstructions are indicated with a black box. Where indicated, post-processing of cryo-EM maps was performed using the EMReady2^58^ software package.

**Figure S3.**
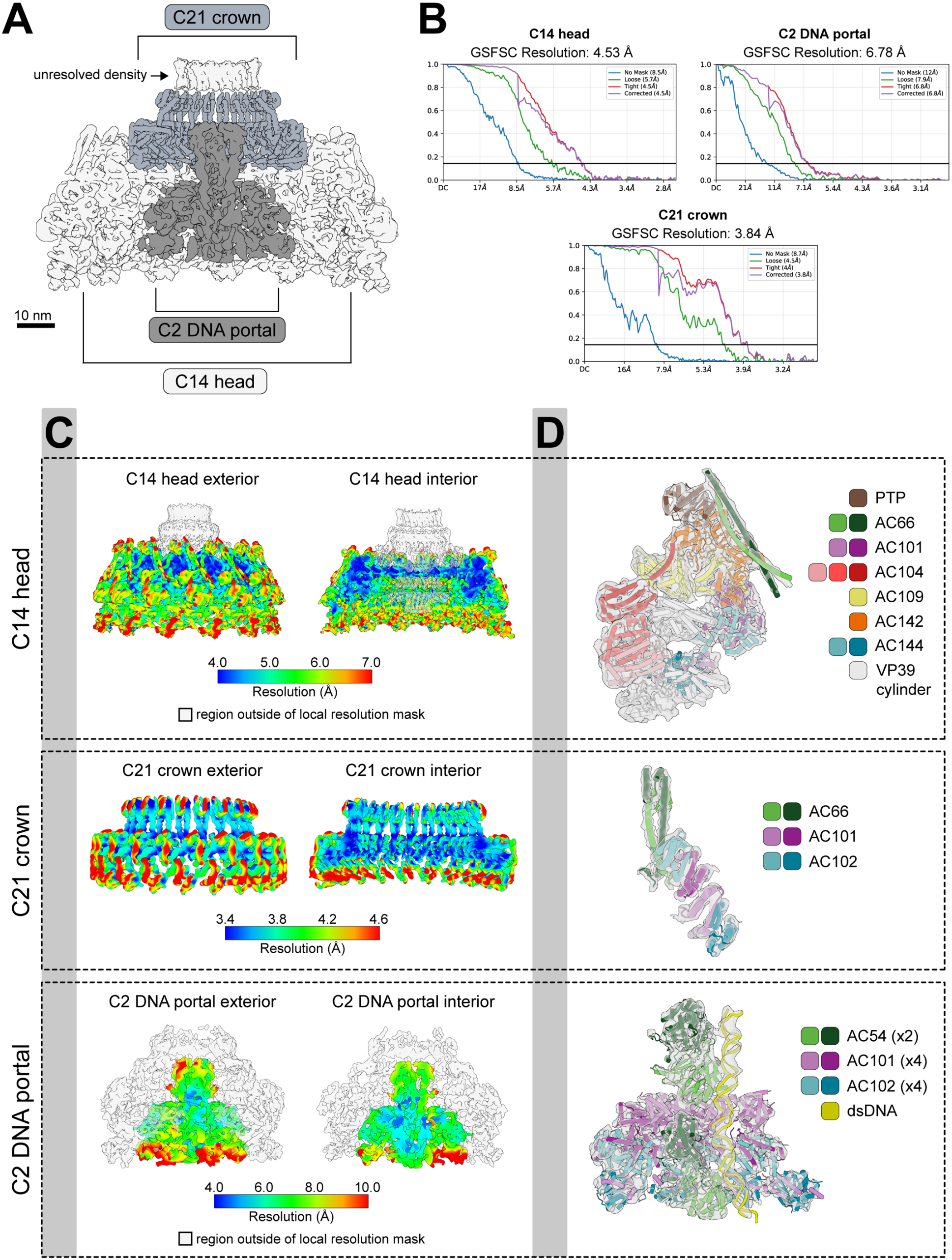
Cryo-EM reconstruction of the AcMNPV capsid head. **(A)** The complete capsid head was resolved as three separate final local reconstructions, each corresponding to a distinct sub-structure grouped according to its point-group symmetry. **(B)** GSFSC curves for the final reconstruction of each sub-structure of the capsid head, calculated in CryoSPARC. The black horizontal line represents the 0.143 FSC threshold used to determine resolution of the maps. **(C)** Exterior and interior surface views of the various sub-structures of the capsid head colored by local resolution (Å), as indicated by the colored scales. Regions that fall outside the local resolution mask are colored semi-transparent grey. **(D)** Rigid-body fitting of the published C14 (PDB 9H2J^38^), C21 (PDB 9H2K^38^), and C2 (PDB 9H2H^38^) asymmetric units into their corresponding cryo-EM densities from our reconstructions using the “fit in map” command in ChimeraX^59^.

**Figure S4.**
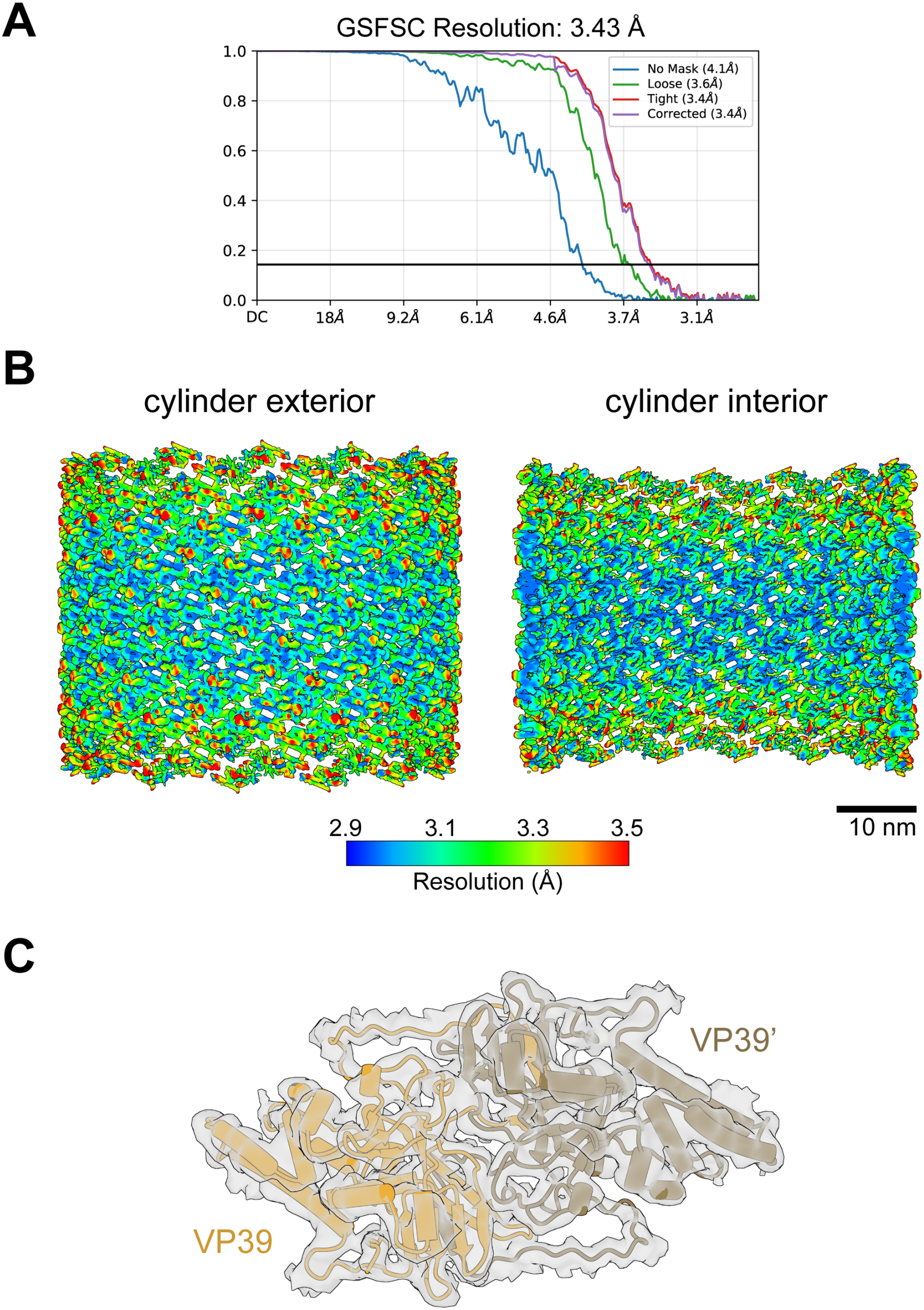
Cryo-EM reconstruction of the AcMNPV capsid cylinder. **(A)** GSFSC curve for the final reconstruction of the capsid cylinder, calculated in CryoSPARC. The black horizontal line represents the 0.143 FSC threshold used to determine resolution of the map. **(B)** Exterior and interior surface views of the capsid cylinder colored by local resolution (Å), as indicated by the colored scale. **(C)** Rigid-body fitting of the published VP39 dimer model (PDB 9H1S^38^) into its corresponding cryo-EM density from our reconstruction using ChimeraX.

**Figure S5.**
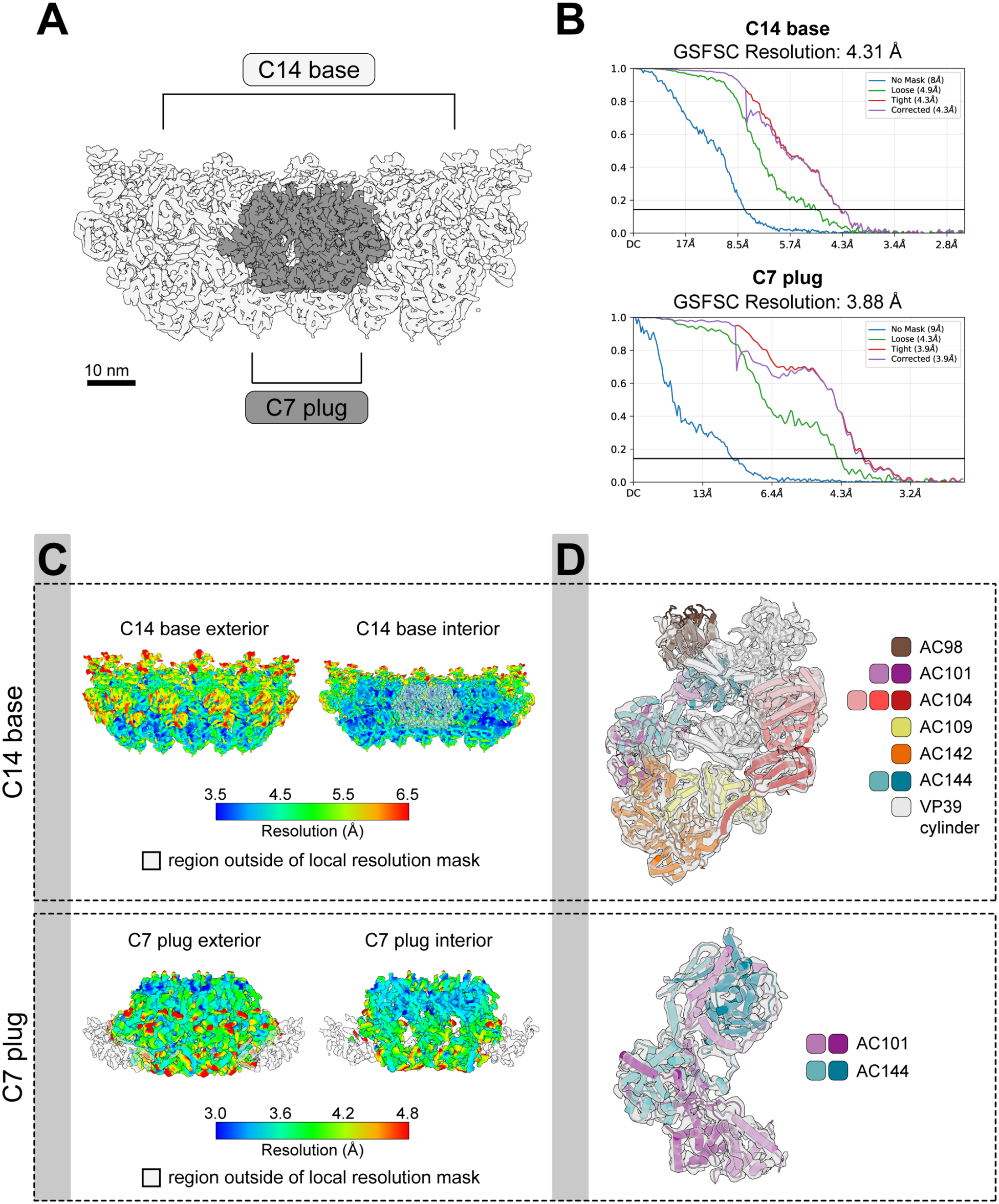
Cryo-EM reconstruction of the AcMNPV capsid base. **(A)** The complete capsid base was resolved as two separate final local reconstructions, each corresponding to a distinct sub-structure grouped according to its point-group symmetry. **(B)** GSFSC curves for the final reconstruction of each sub-structure of the capsid base, calculated in CryoSPARC. The black horizontal line represents the 0.143 FSC threshold used to determine resolution of the maps. **(C)** Exterior and interior surface views of the various sub-structures of the capsid base colored by local resolution (Å), as indicated by the colored scales. Regions that fall outside the local resolution mask are colored semi-transparent grey. **(D)** Rigid-body fitting of the published C14 (PDB 9H2B^38^) and C7 (PDB 9H2C^38^) asymmetric units into their corresponding cryo-EM densities from our reconstructions using ChimeraX.

**Figure S6.**
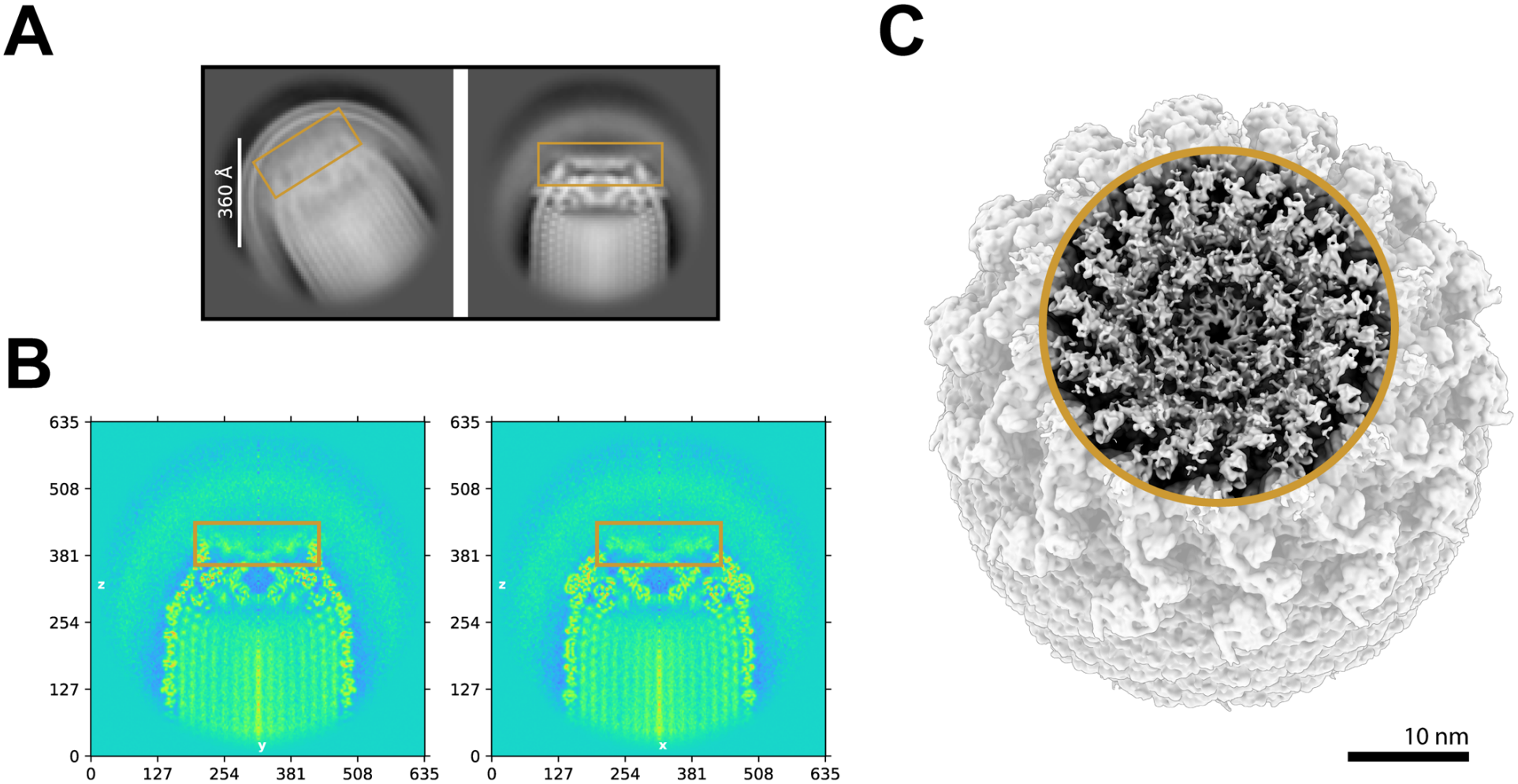
Diffuse density at the base of the AcMNPV capsid. **(A)** Representative 2D class averages of the capsid base. Diffuse density, tentatively assigned to the viral protein P78/83^39^, is boxed in yellow. **(B)** Orthogonal cross-sections and **(C)** 3D volume from a non-uniform refinement of the capsid base with C7 symmetry imposed. The diffuse density is marked yellow in both **B** and **C**.

**Figure S7.**
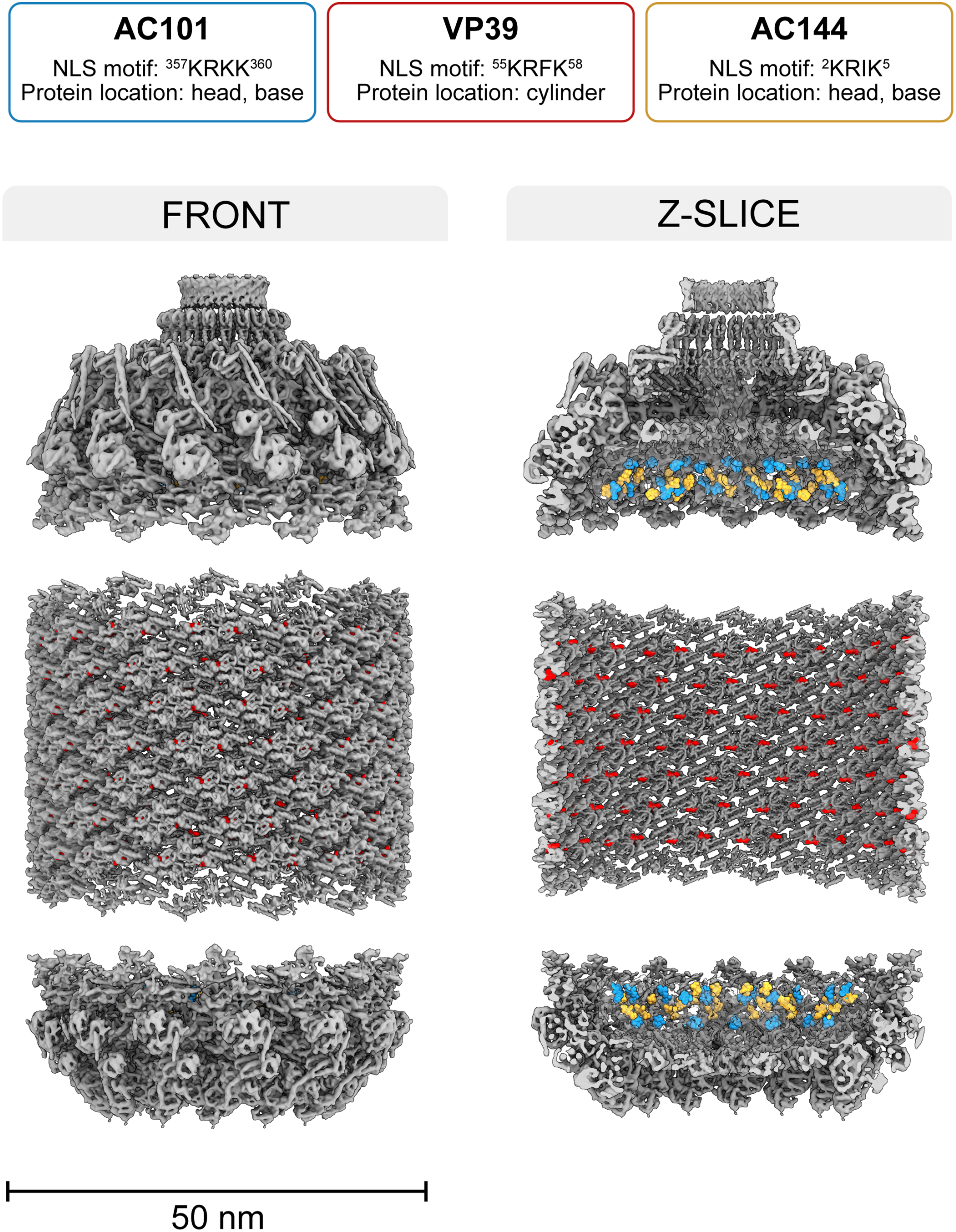
Internally buried NLS motifs within the intact AcMNPV capsid. Baculovirus capsid proteins AC101, VP39, and AC144 harbor either experimentally demonstrated or computationally predicted NLS motifs (Table S3). AC101 (blue), VP39 (red), AC144 (yellow) NLS motif residues are positioned within the capsid structure according to published models (AC101: PDB 9H2J, 9H2H, 9H2B, and 9H2C; VP39: PDB 9H1S; AC144: PDB 9H2J, 9H2H, 9H2B, and 9H2C)^38^ and depicted as spheres. The AC101 and AC144 NLS motifs are unresolved in both the published models^38–41^ and our density; therefore, the six terminal residues closest to these motifs are shown. Depending on chain, the AC101 NLS is extended 22–31 residues beyond those shown, whereas the AC144 NLS is extended 1–42 residues beyond those shown.

**Figure S8.**
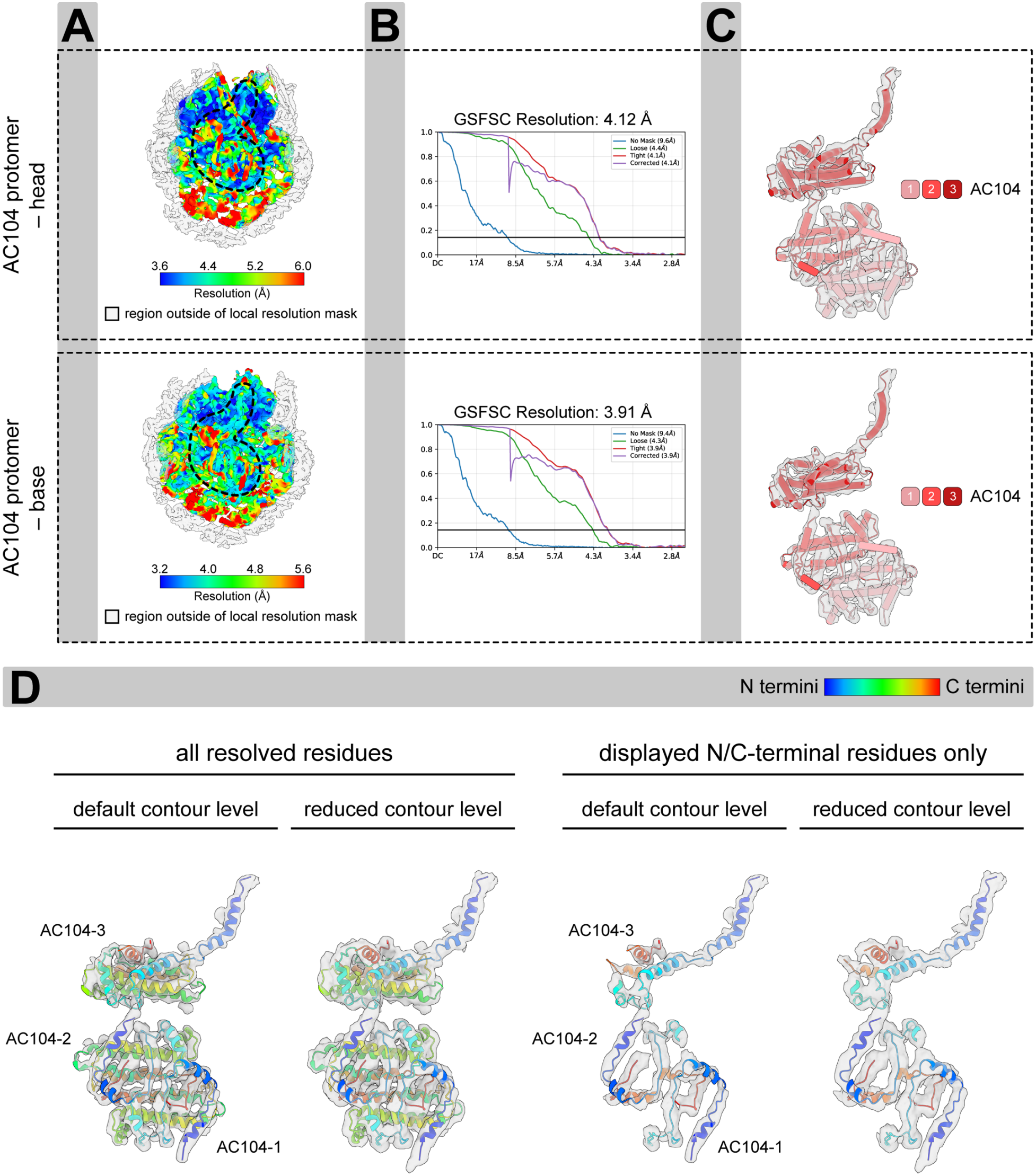
Local refinement of the AC104 protomer at the capsid head and base. **(A)** Surface views of the AC104 protomer (AC104-1/AC104-2/AC104-3; dashed outline) at the capsid head and base, colored by local resolution (Å indicated by the colored scales). Regions that fall outside the local resolution mask are colored semi-transparent grey. **(B)** GSFSC curves for the final reconstructions, calculated in CryoSPARC. The black horizontal line represents the 0.143 FSC threshold used to determine resolution of the maps. **(C)** The AC104 atomic model built into our cryo-EM density map using Rosetta60, Phenix61, and Coot62. **(D)** Comparison of our AC104 protomer model against its unsharpened cryo-EM map shown at two separate contour levels. Models are colored in rainbow from N (blue) to C (red) termini. Map fits are depicted for the entirety of the resolved AC104 homodimer and for the N- and C-terminal residues alone.

**Figure S9.**
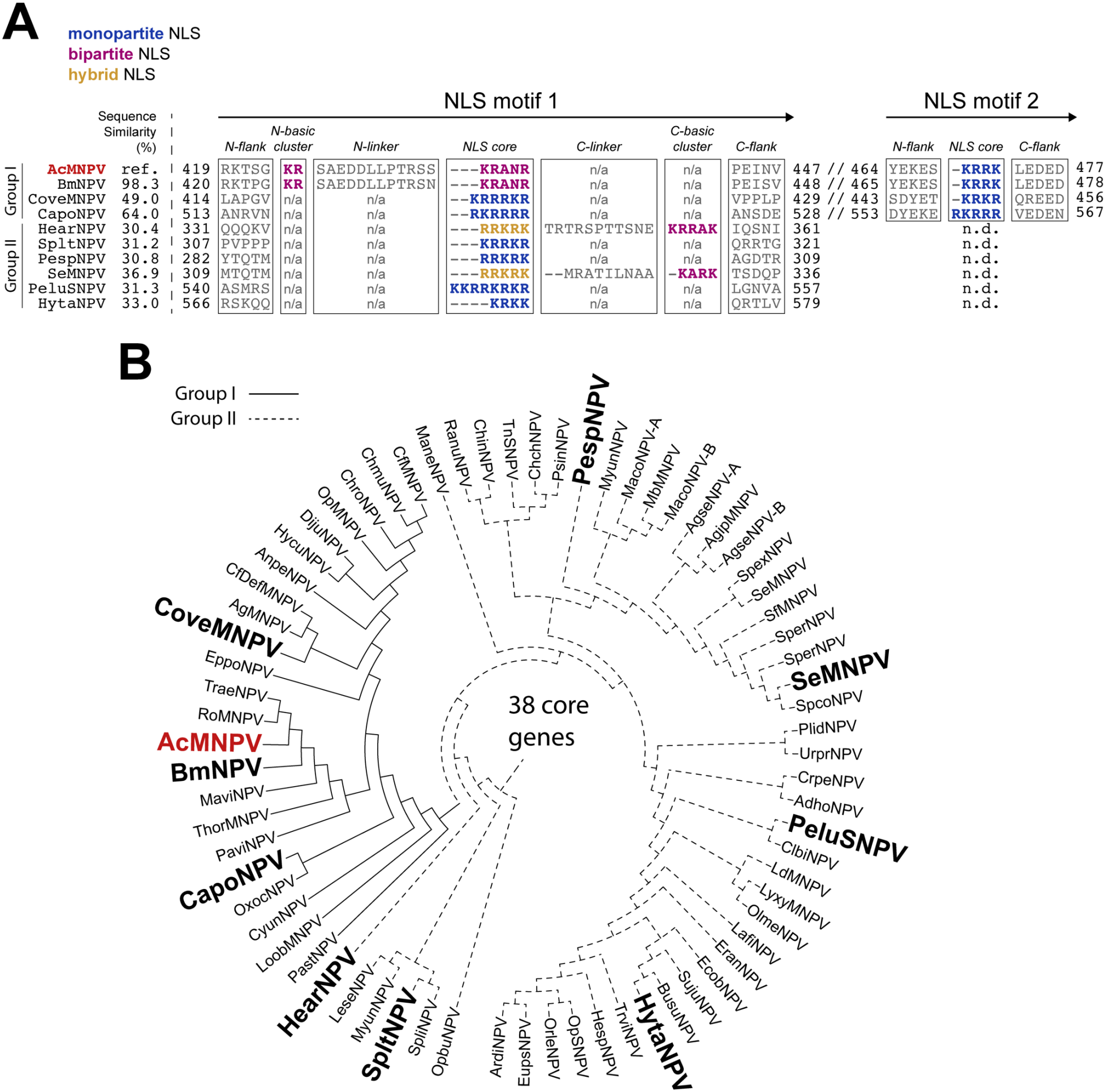
The AC104 NLS motifs are conserved across *Alphabaculovirus* species. **(A)** Alignment of the AcMNPV AC104 NLS motif elements with corresponding NLS motifs from nine diverse Group I/II *Alphabaculovirus* AC104 homologs. The alignment highlights regions of AC104 carrying either monopartite (blue), bipartite (purple), or hybrid (sequences that satisfy criteria for both NLS types; yellow) NLS motifs. The minimum criteria for NLS motifs were defined as follows: monopartite motifs were required to match a core sequence structure of (K/R)(K/R)–X–(K/R), where X represents any amino acid; bipartite motifs were required to contain two clusters of positively charged residues separated by a 9–12 amino acid linker and satisfy a consensus sequence of (K/R)(K/R)–X_9-12_–(K/R)_3/5_, where (K/R)_3/5_ denotes a stretch of amino acids in which any three out of five residues are K/R. Five N/C-terminal flanking residues are included per motif along with corresponding residue numbers. N/C-linker sequences and basic clusters are included for bipartite motifs where applicable. For species lacking a bipartite NLS, linkers and basic clusters are omitted (“n/a”). Sequences are fixed at their C termini with dashes introduced to maintain positional alignment of residues. Breaks in protein sequence are indicated by “//”. Species that lack a second identifiable NLS motif are marked as “n.d.” (not detected). Identification of motifs was supported by sequence analysis using cNLS Mapper. Percent sequence similarity of AC104 homologs was determined by pairwise global alignment of sequences relative to the AcMNPV AC104 sequence (“ref.”) using EMBOSS Needle (BLOSUM62 matrix; default settings)^63^. UniProt^64^ identifiers for the 10 aligned AC104 sequences can be found in *Table S4*. **(B)** The baculovirus phylogenetic tree is adapted from the phylogeny established by the International Committee on Taxonomy of Viruses (ICTV)^65^ and was generated by maximum likelihood analysis of 38 core baculovirus genes across 102 baculovirus species (71 *Alphabaculovirus* species are represented here). The baculovirus phylogeny was visualized using the Interactive Tree of Life (iTOL) web server^66^. Species used in the sequence alignment (**A**) are bolded (AcMNPV, red; other species, black) with Group I and Group II branches represented by solid and dashed lines, respectively. In this visualization, tree branch lengths are not to scale.

**Figure S10.**
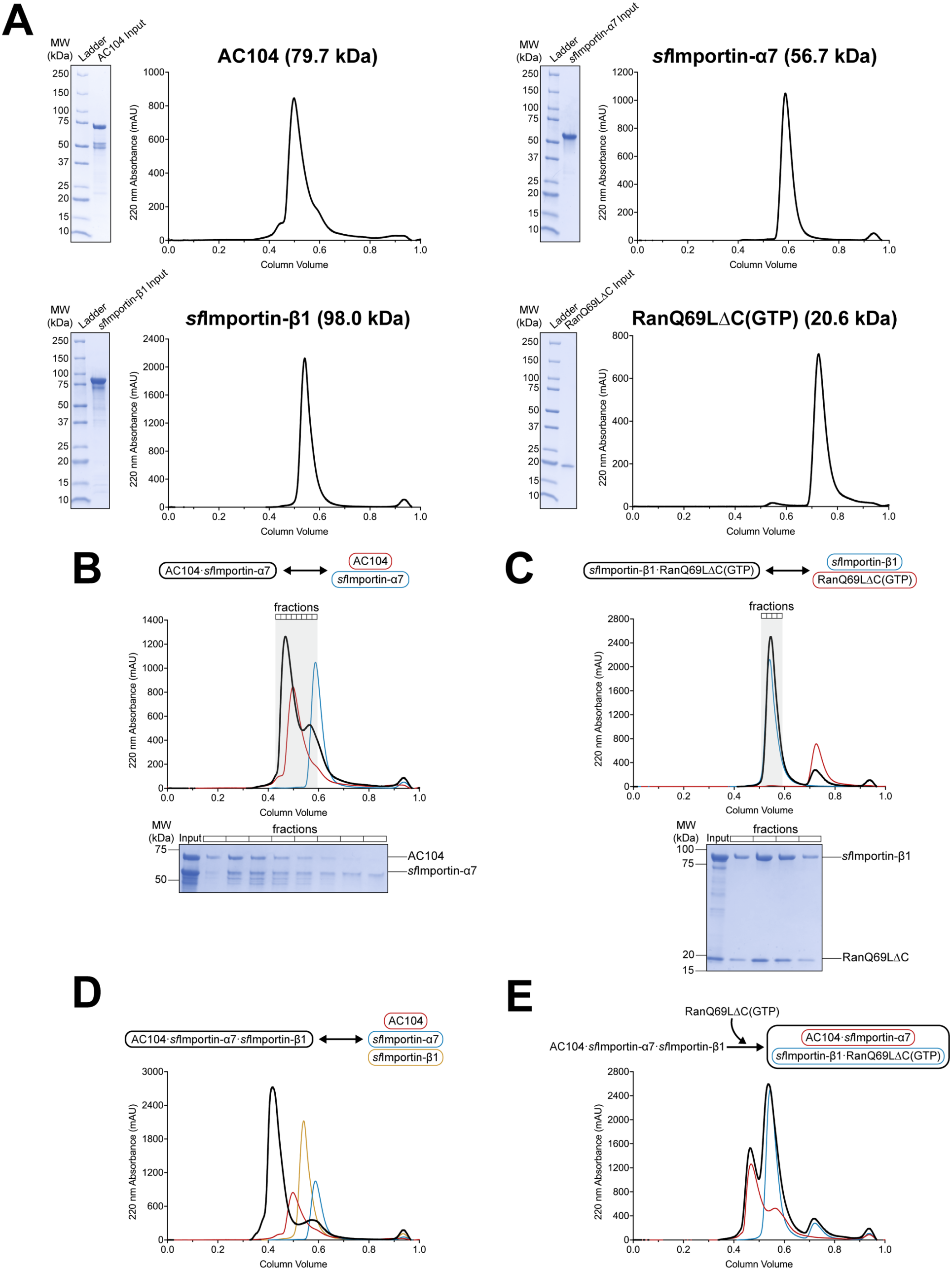
SEC traces of key proteins and complexes in co-elution experiments. All SEC experiments were performed on a Superdex200 Increase 10/300 column. **(A)** AC104 (6.9 µM), *sf*Importin-α7 (6.9 µM), *sf*Importin-β1 (6.9 µM), and RanQ69LΔC(GTP) (10.4 µM) individual SEC runs are shown. Alongside each SEC run is the corresponding protein input on SDS-PAGE. **(B, C)** SEC traces of the AC104(6.9 µM)·*sf*Importin-α7(6.9 µM) complex (**B**, black trace) and the *sf*Importin-β1(6.9 µM)·RanQ69LΔC(GTP)(10.4 µM) complex (**C**, black trace) overlaid with traces for each individual protein component of the complexes at the equivalent molarity (as shown in **A**). SEC traces for the AC104·*sf*Importin-α7 and *sf*Importin-β1·RanQ69LΔC(GTP) complexes are accompanied by an SDS-PAGE of the protein input and peak fractions. **(D)** SEC trace of the AC104(6.9 µM)·*sf*Importin-α7(6.9 µM)·*sf*Importin-β1(6.9 µM) complex (black trace; shown also in Fig. 4) overlaid with traces for each individual protein component of the complex at the equivalent molarity as shown in **A**. **(E)** SEC trace of the AC104(6.9 µM)·*sf*Importin-α7(6.9 µM)·*sf*Importin-β1(6.9 µM) complex after incubation with RanQ69LΔC(GTP) (10.4 µM) (black trace; shown also in Fig. 4) overlaid with traces for the AC104·*sf*Importin-α7 complex (red trace) and the *sf*Importin-β1·RanQ69LΔC(GTP) complex (blue trace), corresponding to the black traces shown in **B** and **C**, respectively.

**Figure S11.**
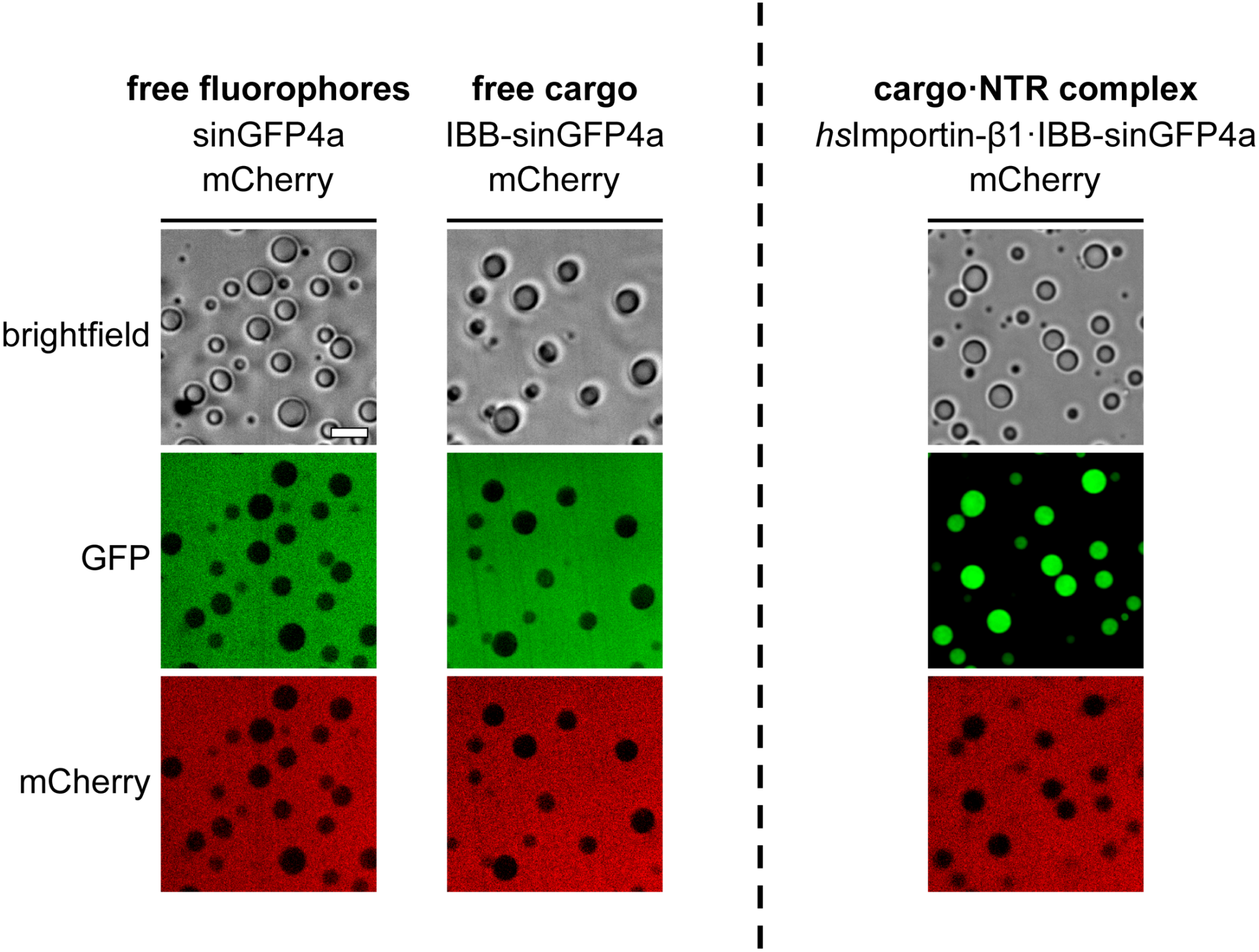
FG-droplets recapitulate transport properties of the NPC FG-phase *in vitro*. Droplets exclude inert fluorescent proteins (i.e. 1 µM sinGFP4a; a super-inert GFP variant or 1 µM mCherry) and free macromolecular cargo (i.e. 1 µM IBB-sinGFP4a) in the absence of a nuclear transport receptor. Upon addition of 1 µM *hs*Importin-β1, IBB-sinGFP4a partitions FG-phase droplets. Scale bar: 5 µm.

**Figure S12.**
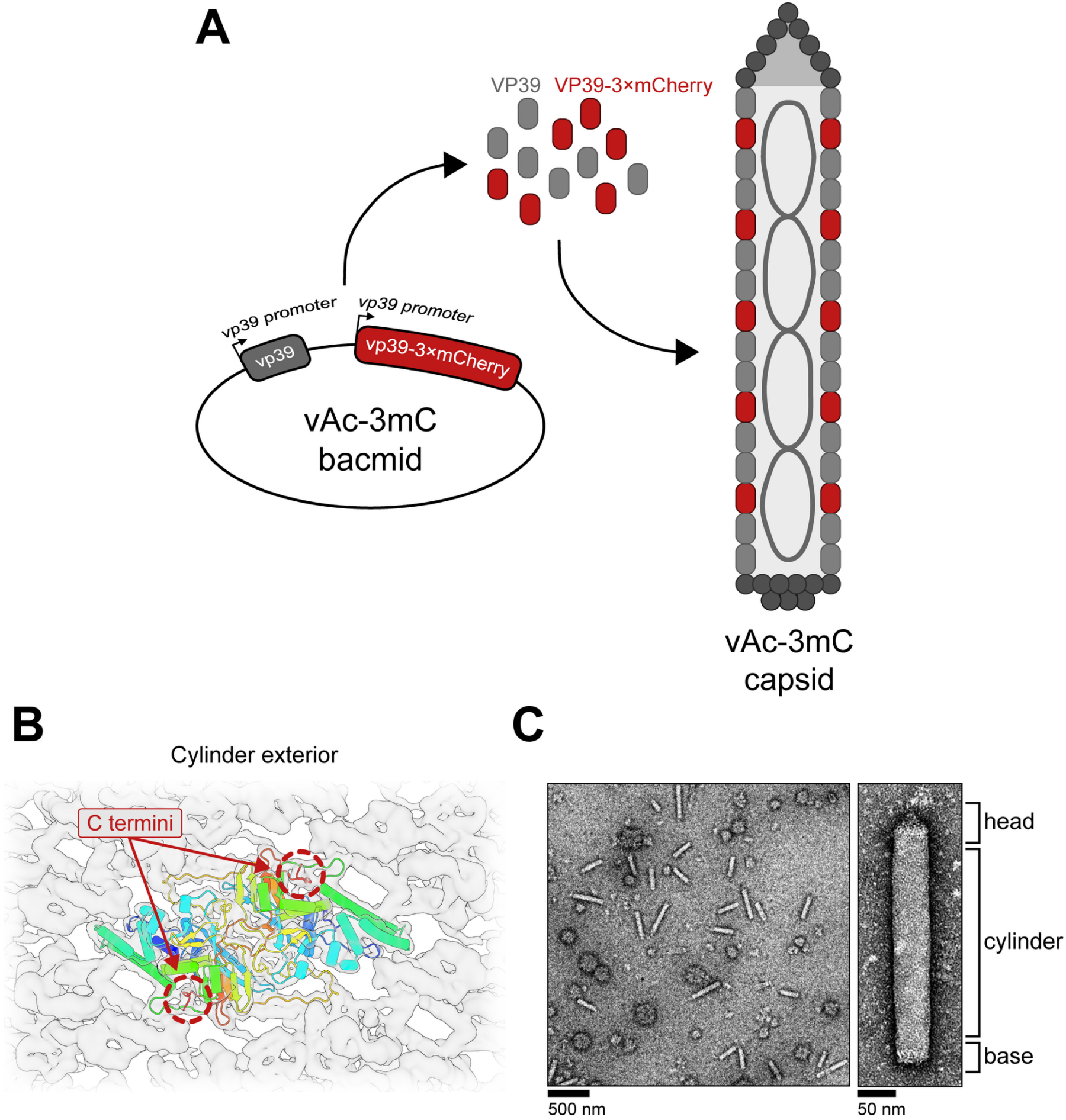
Properties of the vAc-3mC AcMNPV capsid. **(A)** The vAc-3mC bacmid genome contains both a wild-type copy of the *vp39* gene and a copy of *vp39* gene coding for VP39 C-terminally fused to three tandem copies of mCherry^25^. Both genes are under control of independent *vp39* promoters. The resulting vAc-3mC capsid cylinder includes stochastic co-incorporation of both wild-type VP39 and VP39-3×mCherry proteins. **(B)** A VP39 dimer forms the asymmetric unit from which the capsid helical cylinder is composed. Modeling of the VP39 dimer (colored rainbow; PDB 9H1S^38^) into the helical lattice enables location of the VP39 N (blue) and C (red) termini and indicates that the 3×mCherry fusion faces the exterior surface of the capsid. **(C)** Purification of vAc-3mC capsids using a melittin/digitonin treatment result in capsids that remain morphologically intact and monodisperse.

**Figure S13.**
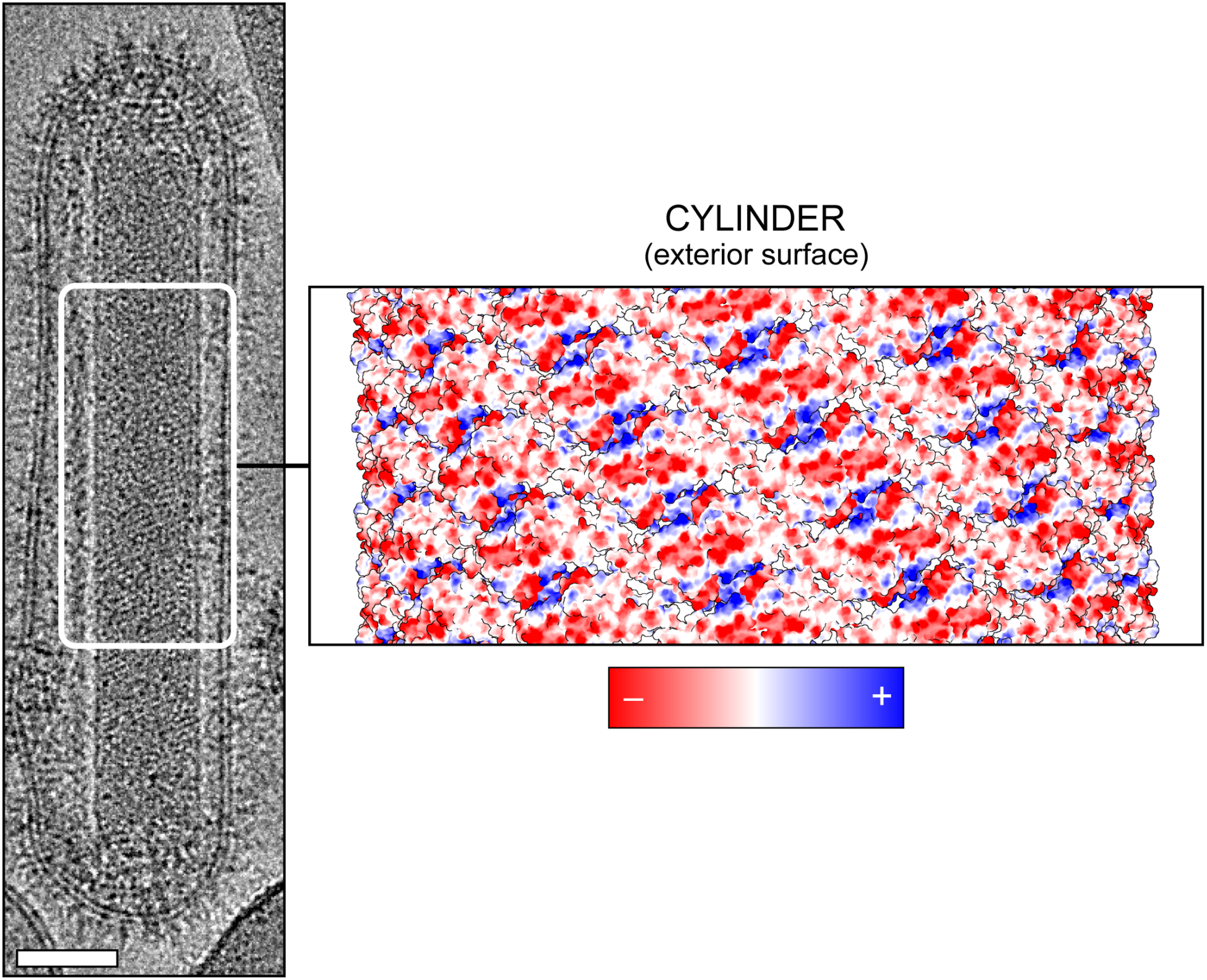
The exterior-facing electrostatic surface potential of the AcMNPV capsid cylinder. The capsid cylinder (cryo-EM micrograph, *left*), carries a net-negative (FG-phobic) electrostatic potential on its exterior surface. The cylinder model was built using the VP39 protein structure (PDB 8VWH^39^) rigid-body fit into our cryo-EM reconstructed map using ChimeraX. The electrostatic potential was calculated and colored from negative (red) to positive (blue) across a range of ±8 kcal/(mol·*e*). Scale bar: 50 nm.

**Table S1.**
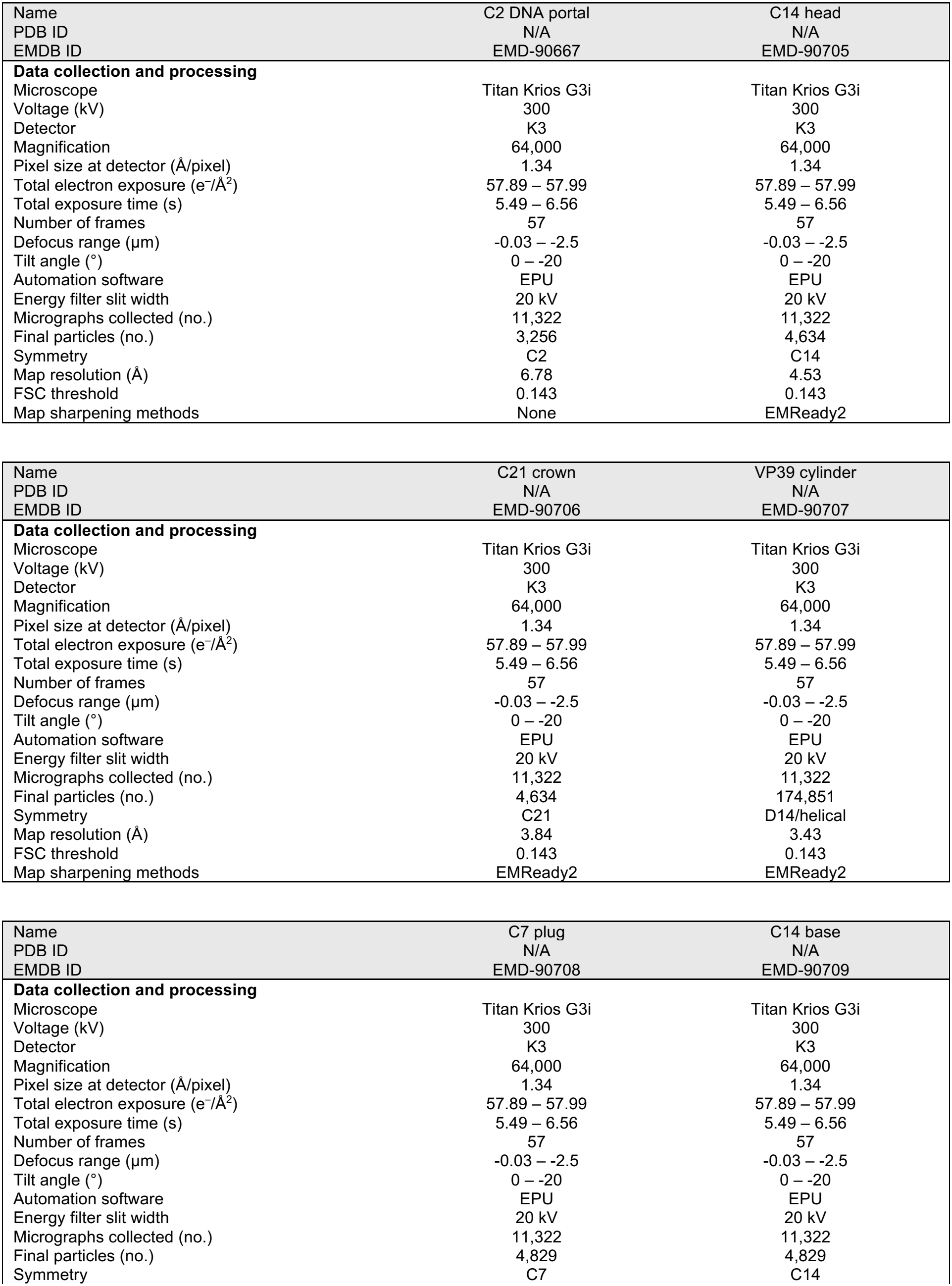
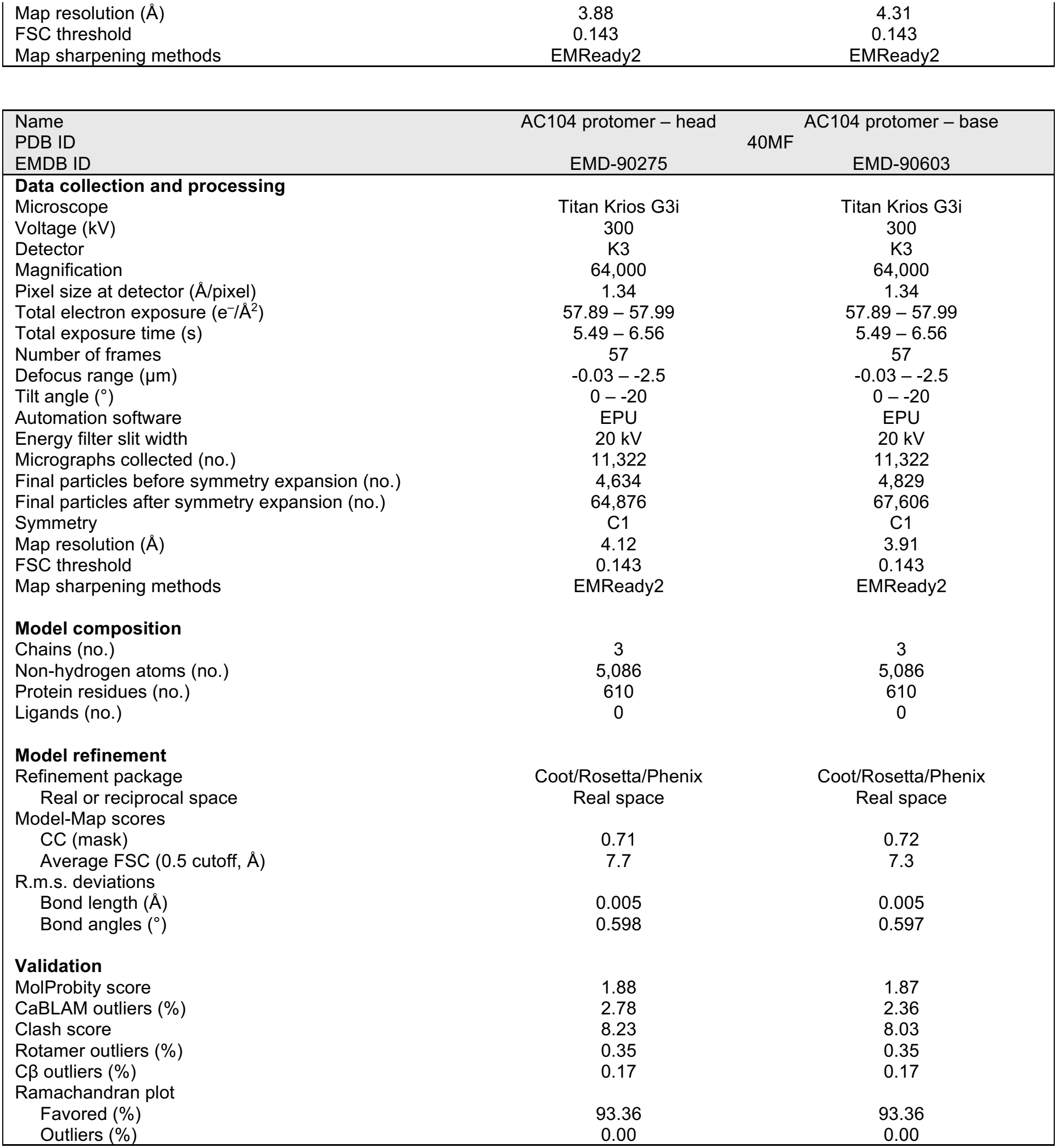
Cryo-EM data collection, refinement, and validation statistics.

| Name | C2 DNA portal | C14 head |
| PDB ID | N/A | N/A |
| EMDB ID | EMD-90667 | EMD-90705 |
|---|---|---|
| **Data collection and processing** |  |  |
| Microscope | Titan Krios G3i | Titan Krios G3i |
| Voltage (kV) | 300 | 300 |
| Detector | K3 | K3 |
| Magnification | 64,000 | 64,000 |
| Pixel size at detector (Å/pixel) | 1.34 | 1.34 |
| Total electron exposure (e<sup>–</sup>/Å<sup>2</sup>) | 57.89 – 57.99 | 57.89 – 57.99 |
| Total exposure time (s) | 5.49 – 6.56 | 5.49 – 6.56 |
| Number of frames | 57 | 57 |
| Defocus range (µm) | -0.03 – -2.5 | -0.03 – -2.5 |
| Tilt angle (°) | 0 – -20 | 0 – -20 |
| Automation software | EPU | EPU |
| Energy filter slit width | 20 kV | 20 kV |
| Micrographs collected (no.) | 11,322 | 11,322 |
| Final particles (no.) | 3,256 | 4,634 |
| Symmetry | C2 | C14 |
| Map resolution (Å) | 6.78 | 4.53 |
| FSC threshold | 0.143 | 0.143 |
| Map sharpening methods | None | EMReady2 |
| Name | C21 crown | VP39 cylinder |
| PDB ID | N/A | N/A |
| EMDB ID | EMD-90706 | EMD-90707 |
| **Data collection and processing** |  |  |
| Microscope | Titan Krios G3i | Titan Krios G3i |
| Voltage (kV) | 300 | 300 |
| Detector | K3 | K3 |
| Magnification | 64,000 | 64,000 |
| Pixel size at detector (Å/pixel) | 1.34 | 1.34 |
| Total electron exposure (e<sup>–</sup>/Å<sup>2</sup>) | 57.89 – 57.99 | 57.89 – 57.99 |
| Total exposure time (s) | 5.49 – 6.56 | 5.49 – 6.56 |
| Number of frames | 57 | 57 |
| Defocus range (µm) | -0.03 – -2.5 | -0.03 – -2.5 |
| Tilt angle (°) | 0 – -20 | 0 – -20 |
| Automation software | EPU | EPU |
| Energy filter slit width | 20 kV | 20 kV |
| Micrographs collected (no.) | 11,322 | 11,322 |
| Final particles (no.) | 4,634 | 174,851 |
| Symmetry | C21 | D14/helical |
| Map resolution (Å) | 3.84 | 3.43 |
| FSC threshold | 0.143 | 0.143 |
| Map sharpening methods | EMReady2 | EMReady2 |
| Name | C7 plug | C14 base |
| PDB ID | N/A | N/A |
| EMDB ID | EMD-90708 | EMD-90709 |
| **Data collection and processing** |  |  |
| Microscope | Titan Krios G3i | Titan Krios G3i |
| Voltage (kV) | 300 | 300 |
| Detector | K3 | K3 |
| Magnification | 64,000 | 64,000 |
| Pixel size at detector (Å/pixel) | 1.34 | 1.34 |
| Total electron exposure (e<sup>–</sup>/Å<sup>2</sup>) | 57.89 – 57.99 | 57.89 – 57.99 |
| Total exposure time (s) | 5.49 – 6.56 | 5.49 – 6.56 |
| Number of frames | 57 | 57 |
| Defocus range (µm) | -0.03 – -2.5 | -0.03 – -2.5 |
| Tilt angle (°) | 0 – -20 | 0 – -20 |
| Automation software | EPU | EPU |
| Energy filter slit width | 20 kV | 20 kV |
| Micrographs collected (no.) | 11,322 | 11,322 |
| Final particles (no.) | 4,829 | 4,829 |
| Symmetry | C7 | C14 |
| Map resolution (Å) | 3.88 | 4.31 |
| FSC threshold | 0.143 | 0.143 |
| Map sharpening methods | EMReady2 | EMReady2 |
| Name | AC104 protomer – head | AC104 protomer – base |
| PDB ID | 40MF |  |
| EMDB ID | EMD-90275 | EMD-90603 |
| **Data collection and processing** |  |  |
| Microscope | Titan Krios G3i | Titan Krios G3i |
| Voltage (kV) | 300 | 300 |
| Detector | K3 | K3 |
| Magnification | 64,000 | 64,000 |
| Pixel size at detector (Å/pixel) | 1.34 | 1.34 |
| Total electron exposure (e<sup>–</sup>/Å<sup>2</sup>) | 57.89 – 57.99 | 57.89 – 57.99 |
| Total exposure time (s) | 5.49 – 6.56 | 5.49 – 6.56 |
| Number of frames | 57 | 57 |
| Defocus range (µm) | -0.03 – -2.5 | -0.03 – -2.5 |
| Tilt angle (°) | 0 – -20 | 0 – -20 |
| Automation software | EPU | EPU |
| Energy filter slit width | 20 kV | 20 kV |
| Micrographs collected (no.) | 11,322 | 11,322 |
| Final particles before symmetry expansion (no.) | 4,634 | 4,829 |
| Final particles after symmetry expansion (no.) | 64,876 | 67,606 |
| Symmetry | C1 | C1 |
| Map resolution (Å) | 4.12 | 3.91 |
| FSC threshold | 0.143 | 0.143 |
| Map sharpening methods | EMReady2 | EMReady2 |
| **Model composition** |  |  |
| Chains (no.) | 3 | 3 |
| Non-hydrogen atoms (no.) | 5,086 | 5,086 |
| Protein residues (no.) | 610 | 610 |
| Ligands (no.) | 0 | 0 |
| **Model refinement** |  |  |
| Refinement package | Coot/Rosetta/Phenix | Coot/Rosetta/Phenix |
| Real or reciprocal space | Real space | Real space |
| Model-Map scores |  |  |
| CC (mask) | 0.71 | 0.72 |
| Average FSC (0.5 cutoff, Å) | 7.7 | 7.3 |
| R.m.s. deviations |  |  |
| Bond length (Å) | 0.005 | 0.005 |
| Bond angles (°) | 0.598 | 0.597 |
| **Validation** |  |  |
| MolProbity score | 1.88 | 1.87 |
| CaBLAM outliers (%) | 2.78 | 2.36 |
| Clash score | 8.23 | 8.03 |
| Rotamer outliers (%) | 0.35 | 0.35 |
| Cβ outliers (%) | 0.17 | 0.17 |
| Ramachandran plot |  |  |
| Favored (%) | 93.36 | 93.36 |
| Outliers (%) | 0.00 | 0.00 |

**Table S2.** *S. frugiperda* importins identified during the capsid co-pelleting assay. The names of *sf*Importins are listed along with their UniProt and NCBI^67^ Gene identifiers. Sequence similarity and identity percentages of *sf*Importins relative to *hs*Importins are provided; the highest similarity/identity values for each *sf*Importin are highlighted. Pairwise alignment was performed using EMBOSS Needle (BLOSUM62 matrix; default settings). For *hs*Importin-α paralogs, their respective α-subfamily is denoted.

|  |  |  | ***sf*Importin** |  |  |  |  |  |  |
| ***hs*Importin-α subfamily** | ***hs*Importin** | **Protein annotation used in this study** | α1 | α4 | α7 | β1 | 5 | 7 | 11 |
|  |  | **UniProt ID** | A0A2H1VR97 | A0A2H1V517 | A0A2H1WUS7 | A0A9R0ENB8 | A0A2H1V8C6 | A0A9R0DII1 | A0A9R0DBN9 |
|  |  | **NCBI Gene ID** | 118280503 | 126912176 | 118268141 | 118273495 | 118262844 | 118279335 | 118273970 |
|---|---|---|---|---|---|---|---|---|---|
| α2 | α1 | identity | 44.90% | 49.30% | 45.90% | – | – | – | – |
|  |  | similarity | 62.10% | 66.70% | 62.60% | – | – | – | – |
| α3 | α3 | identity | 40.60% | 68.80% | 47.50% | – | – | – | – |
|  |  | similarity | 58.40% | 82.20% | 63.70% | – | – | – | – |
| α3 | α4 | identity | 40.60% | 68.30% | 46.50% | – | – | – | – |
|  |  | similarity | 57.70% | 81.60% | 62.60% | – | – | – | – |
| α1 | α5 | identity | 39.40% | 45.00% | 62.20% | – | – | – | – |
|  |  | similarity | 56.70% | 62.50% | 75.60% | – | – | – | – |
| α1 | α6 | identity | 40.80% | 46.10% | 62.10% | – | – | – | – |
|  |  | similarity | 56.30% | 62.00% | 75.00% | – | – | – | – |
| α1 | α7 | identity | 40.10% | 46.50% | 63.80% | – | – | – | – |
|  |  | similarity | 57.60% | 63.60% | 76.00% | – | – | – | – |
| α2 | α8 | identity | 42.20% | 43.20% | 40.80% | – | – | – | – |
|  |  | similarity | 60.20% | 61.40% | 59.80% | – | – | – | – |
|  | β1 | identity | – | – | – | 67.00% | – | – | – |
|  |  | similarity | – | – | – | 79.80% | – | – | – |
|  | 4 | identity | – | – | – | – | 22.90% | 16.30% | 18.80% |
|  |  | similarity | – | – | – | – | 40.70% | 27.50% | 30.20% |
|  | 5 | identity | – | – | – | – | 51.70% | 15.50% | 13.20% |
|  |  | similarity | – | – | – | – | 70.60% | 29.40% | 23.50% |
|  | 7 | identity | – | – | – | – | 15.80% | 50.30% | 17.40% |
|  |  | similarity | – | – | – | – | 27.70% | 70.20% | 32.50% |
|  | 8 | identity | – | – | – | – | 15.10% | 46.80% | 18.30% |
|  |  | similarity | – | – | – | – | 29.00% | 68.30% | 34.90% |
|  | 9 | identity | – | – | – | – | 17.50% | 17.60% | 18.70% |
|  |  | similarity | – | – | – | – | 29.70% | 33.20% | 32.20% |
|  | 11 | identity | – | – | – | – | 17.30% | 16.10% | 41.60% |
|  |  | similarity | – | – | – | – | 32.40% | 31.30% | 60.50% |

**Table S3.**
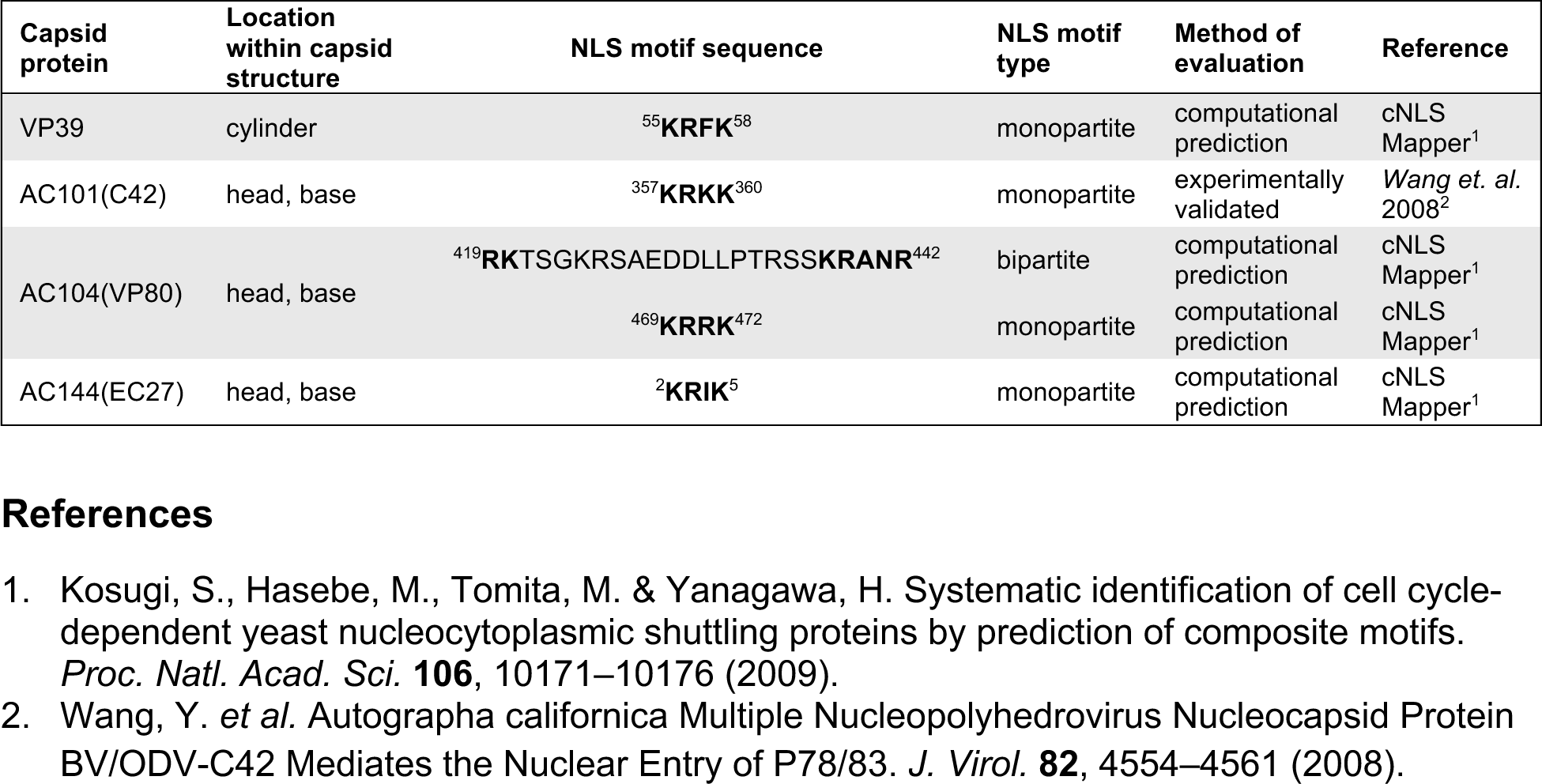
AcMNPV capsid proteins harboring NLS motifs. Listed are the names and locations of AcMNPV capsid proteins containing NLS motifs. For each motif, the specific sequence and NLS classification (monopartite or bipartite) are indicated. Core NLS motif residues are bolded, and the computational or experimental method used to validate each NLS is referenced.

| **Capsid protein** | **Location within capsid structure** | **NLS motif sequence** | **NLS motif type** | **Method of evaluation** | **Reference** |
|---|---|---|---|---|---|
| VP39 | cylinder | <sup>55</sup>**KRFK**<sup>58</sup> | monopartite | computational prediction | cNLS Mapper<sup>1</sup> |
| AC101(C42) | head, base | <sup>357</sup>**KRKK**<sup>360</sup> | monopartite | experimentally validated | *Wang et. al.* 2008<sup>2</sup> |
| AC104(VP80) | head, base | <sup>419</sup>**RK**TSGKRSAEDDLLPTRSS**KRANR**<sup>442</sup> | bipartite | computational prediction | cNLS Mapper<sup>1</sup> |
|  |  | <sup>469</sup>**KRRK**<sup>472</sup> | monopartite | computational prediction | cNLS Mapper<sup>1</sup> |
| AC144(EC27) | head, base | <sup>2</sup>**KRIK**<sup>5</sup> | monopartite | computational prediction | cNLS Mapper<sup>1</sup> |

**References**
1. Kosugi, S., Hasebe, M., Tomita, M. & Yanagawa, H. Systematic identification of cell cycle-dependent yeast nucleocytoplasmic shuttling proteins by prediction of composite motifs. *Proc. Natl. Acad. Sci.* **106**, 10171–10176 (2009).
2. Wang, Y. *et al.* Autographa californica Multiple Nucleopolyhedrovirus Nucleocapsid Protein BV/ODV-C42 Mediates the Nuclear Entry of P78/83. *J. Virol.* **82**, 4554–4561 (2008).

**Table S4.**
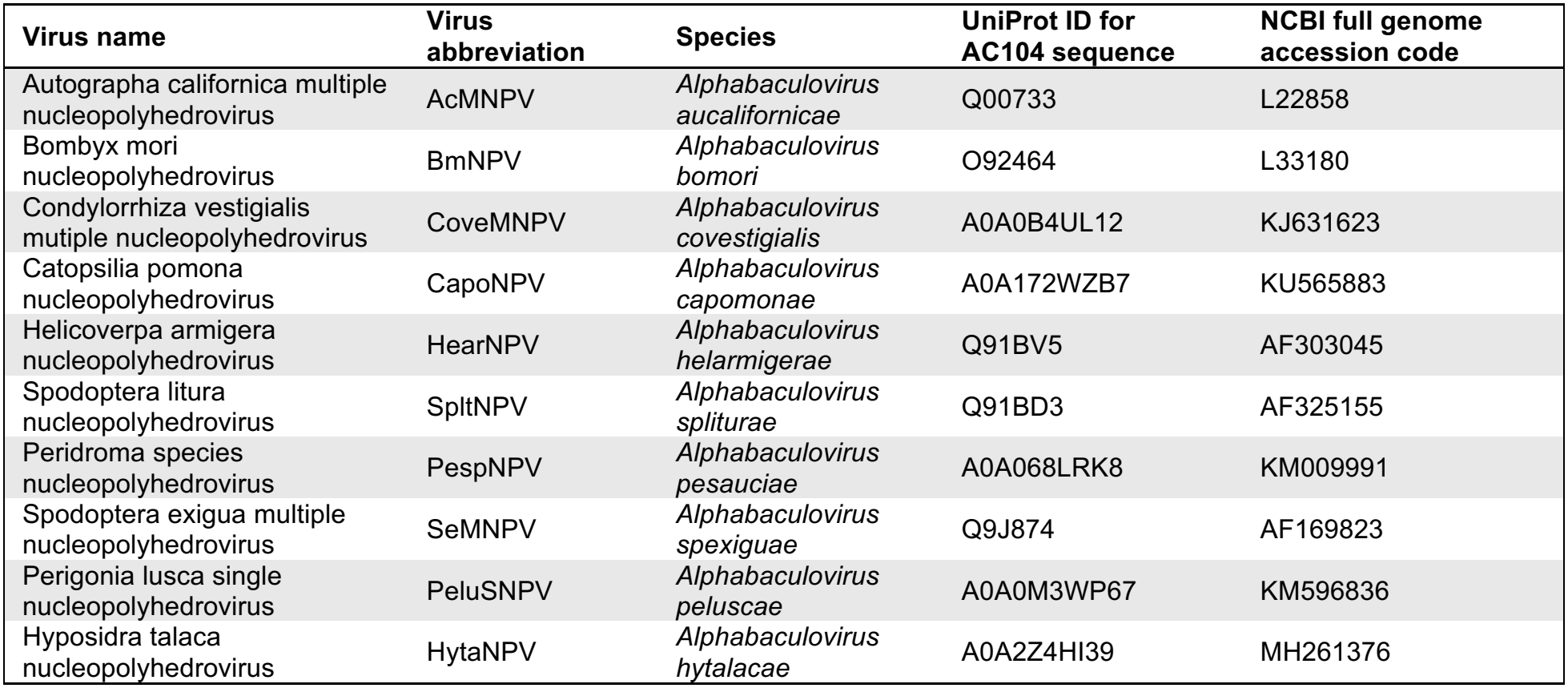
AC104 *Alphabaculovirus* sequences. Sequence and species information of the 10 AC104 *Alphabaculovirus* homologs used for sequence alignment in *Fig. S9*.

| **Virus name** | **Virus abbreviation** | **Species** | **UniProt ID for AC104 sequence** | **NCBI full genome accession code** |
|---|---|---|---|---|
| Autographa californica multiple nucleopolyhedrovirus | AcMNPV | *Alphabaculovirus aucalifornicae* | Q00733 | L22858 |
| Bombyx mori nucleopolyhedrovirus | BmNPV | *Alphabaculovirus bomori* | O92464 | L33180 |
| Condylorrhiza vestigialis mutiple nucleopolyhedrovirus | CoveMNPV | *Alphabaculovirus covestigialis* | A0A0B4UL12 | KJ631623 |
| Catopsilia pomona nucleopolyhedrovirus | CapoNPV | *Alphabaculovirus capomonae* | A0A172WZB7 | KU565883 |
| Helicoverpa armigera nucleopolyhedrovirus | HearNPV | *Alphabaculovirus helarmigerae* | Q91BV5 | AF303045 |
| Spodoptera litura nucleopolyhedrovirus | SpltNPV | *Alphabaculovirus spliturae* | Q91BD3 | AF325155 |
| Peridroma species nucleopolyhedrovirus | PespNPV | *Alphabaculovirus pesauciae* | A0A068LRK8 | KM009991 |
| Spodoptera exigua multiple nucleopolyhedrovirus | SeMNPV | *Alphabaculovirus spexiguae* | Q9J874 | AF169823 |
| Perigonia lusca single nucleopolyhedrovirus | PeluSNPV | *Alphabaculovirus peluscae* | A0A0M3WP67 | KM596836 |
| Hyposidra talaca nucleopolyhedrovirus | HytaNPV | *Alphabaculovirus hytalacae* | A0A2Z4HI39 | MH261376 |

**Table S5.** Proteins used within this study.

| **Protein name** | **Notable modifications** | **Derivation** | **UniProt ID** | **Purification tag** | **Figure(s)** |
|---|---|---|---|---|---|
| AC104 | None | Autographa californica multiple nucleopolyhedrovirus | Q00733 | N-terminal His<sub>14</sub>-bdSUMO | 4, S10 |
| *sf*Importin-α7 | None | *Spodoptera frugiperda* | A0A2H1WUS7 | N-terminal His<sub>14</sub>-bdSUMO | 4, 5, 6, S10 |
| *sf*Importin-β1 | None | *Spodoptera frugiperda* | A0A9R0ENB8 | N-terminal His<sub>14</sub>-bdSUMO | 4, 5, 6, S10 |
| RanQ69LΔC | Q69L substitution, C-terminal truncation (residues 1–180) | *Homo sapiens* | P62826 | N-terminal His<sub>14</sub>-bdSUMO | 4, 5, 6, S10 |
| *hs*Importin-β1 | None | *Homo sapiens* | Q14974 | N-terminal His<sub>6</sub>-SUMO-3C | S11 |
| sinGFP4a | None | synthetic | N/A | N-terminal His<sub>14</sub>-bdSUMO | 5, 6, S11 |
| mCherry | None | synthetic | N/A | N-terminal His<sub>14</sub>-bdSUMO | 5, 6, S11 |
| IBB-sinGFP4a | *hs*Importin-α1 (residues 3–63) and sinGFP4a fusion | *Homo sapiens* (*hs*Importin-α1); synthetic (sinGFP4a) | P52292 (*hs*Importin-α1); N/A (sinGFP4a) | N-terminal His<sub>14</sub>-bdSUMO | S11 |

